# Invaded epithelial cells restrain miR-17∼92 activity to limit Shigella flexneri infection

**DOI:** 10.64898/2026.11.29.770034

**Authors:** Raphaël Hochländer, Nathan Broussaudier, Johana Chicher, Philippe Hammann, Jérémy Fraering, Erika Girardi, Benoit Marteyn, Richard Patryk Ngondo

## Abstract

The infection of epithelial cells by invasive bacteria triggers a transcriptional program in both invaded and bystander cells, which bulk transcriptomic analyses cannot distinguish from the regulations that follow pathogen internalization. We combined orthogonal organic phase separation with the metabolic labeling of nascent RNA in *Shigella flexneri*-invaded intestinal epithelial cells sorted from bystanders. We found that infection depletes a large part of the host proteome from the RNA-bound fraction, including factors of the miRNA pathway, with little change in their overall abundance. In addition the invaded cells accumulate pre-existing transcripts enriched in targets of the miR-17∼92 cluster. MIR17HG is transcriptionally repressed and the activity of the cluster is reduced, while the levels of its mature miRNAs remain unchanged. Artificially activating the cluster increases infection, whereas inhibiting or deleting it reduces the intracellular survival and replication of *Shigella* but not *Salmonella*. Functional studies of miRNAs in *Shigella* infection have so far perturbed single miRNAs. Our data reveal instead a locus regulated as a unit, and show that invaded cells lower its activity as a strategy to restrict the pathogen.

## INTRODUCTION

The massive changes in gene expression which follow bacterial invasion arise from several sources. Recognition of the pathogen triggers a host defense program which includes inflammation, the secretion of mediators and the mobilization of intracellular defenses, while the pathogen itself acts on host gene expression to dampen these responses and to establish a niche favorable to its replication (1). Determining the contribution of each source to these changes is challenging because measurements are typically made in mixed cell populations, making it difficult to distinguish infected cells from stimulated-only cells. It is also difficult to disentangle the contributions of RNA synthesis and RNA degradation to changes in RNA abundance (2, 3). *Shigella flexneri (S. flexneri)* provide particularly relevant model, since its infection combines a strong inflammatory response with an extensive manipulation of host processes by secreted effectors (4, 5). The changes in gene expression which result from *S. flexneri* invasion have been described mainly at the transcriptional level, and their post-transcriptional layer remains poorly characterized.

*S. flexneri*, the agent of bacillary dysentery, invades the colonic epithelium, escapes from the entry vacuole and replicates in the cytosol, from which it moves by actin-based motility and spreads to the adjacent cells (4). The bacterium is detected at several stages of this process, by receptors distributed at the cell surface, endosomes or in the cytosol (6, 7). In the cytosol, NOD1 recognizes the peptidoglycan fragments released by invasive *S. flexneri* (8, 9), while caspase-4 directly binds cytosolic LPS (7, 10). These recognition events converge on NF-κB and on inflammasome signaling, and they trigger an inflammatory program which extensively remodels host gene expression (7, 11, 12). This program extends beyond bacteria-harboring cells to neighboring cells. This propagation involves paracrine stimulation and the spread of NF-κB and MAP kinase activation from cell to cell (13, 14), as well as the release of extracellular ATP, which is itself restricted by the bacterium (15). These routes amplify the inflammatory output of the epithelium well beyond the sites of invasion. An infected monolayer therefore contains at least two populations of responding cells, those which harbor bacteria and the bystanders which, have been stimulated and often outnumber the former.

The cytosol is not a permissive refuge. Once inside the cells, the bacteria face the conserved mechanisms of cell-autonomous immunity (16–18). *S. flexneri* is entrapped in septin cage-like structures which block actin tail formation and route the bacteria towards lysosomes (19, 20), it is targeted by xenophagy (21, 22), coated by guanylate-binding proteins which restrict its motility (23, 24) and is eliminated, together with the cell it occupies, through caspase-4-dependent pyroptosis (25, 26).

To establish and preserve its intracellular niche, *Shigella* injects a large set of effectors through its type III secretion system (5). Most of these effectors act directly on host proteins and promote the entry of the bacterium, its escape from the vacuole, its motility, and the suppression of cell death and of immune signaling (27). Several of these activities also modify host gene expression indirectly throught the alteration of MAPK and NF-κB signaling (28, 29). In an infected epithelial cell monolayer, these effector-driven changes are therefore superimposed on the recognition-driven program shared with the bystanders, which bulk measurements cannot separate (30).

The regulations acting downstream of transcription are a less explored dimension of the *Shigella*-host interaction. RNA binding proteins (RBPs) determine the stability, the localization and the translation of transcripts, as well as their splicing and their chemical modification, and their repertoire extends well beyond the proteins carrying canonical RNA binding domains (31). Attempts to determine whether *Shigella* effectors act directly on this layer by systematically searching bacterial secreted proteins for canonical RNA-binding motifs have been unsuccessful so far (32). More recently, bacterial proteins lacking canonical RNA-binding domains have been shown to modulate RIG-I signaling in *Listeria monocytogenes* (33) and modify host mRNAs in *Legionella pneumophila* (34). One *Legionella pneumophila* secreted effector has been described to inhibit the host CCR4–NOT deadenylase and blocks mRNA decay (35). How *S. flexneri* infection reshapes the RNA-bound proteome of an invaded epithelial cell remains an open question.

Among the post-transcriptional regulators, micro RNAs (miRNAs) represent an important class of regulatory molecules. These 21–22-nucleotide non-coding RNAs are loaded into Argonaute proteins and guide them to partially complementary target sites, predominantly located in 31UTRs, where they repress translation and accelerate transcript deadenylation and decay. Target recognition relies primarily on base pairing with the miRNA seed region (nucleotides 2–8), with an 8-mer site consisting of perfect complementarity to this region and an adenine opposite nucleotide 1 representing the strongest canonical target site. Thus, miRNAs sharing the same seed sequence repress overlapping sets of targets (36, 37). miRNAs act on both sides of the host-pathogen interaction, as components of the host defense and as circuits subverted by bacteria to favor infection (38, 39). Functional screens have identified individual miRNAs which restrict or promote the infection by *Salmonella* (40, 41) and by *Shigella* (42–44). Such screens perturb one miRNA at a time, whereas many miRNAs are transcribed as polycistronic clusters whose members converge on functionally related targets, and whose seeds are shared with paralogous loci, so that the activity of a seed family is buffered against the loss of any single member (45). Furthermore, because mature miRNAs are long-lived once loaded into Argonaute, changes in their functional activity may not be reflected by changes in their abundance (46). The miR-17∼92 cluster is the prototype of such a locus. Its host gene MIR17HG yields six miRNAs belonging to four seed families, which are shared with the paralogous clusters miR-106b-25 and miR-106a-363, and its targets are distributed across proliferation, survival and signaling pathways (47). The cluster is induced by MYC and by E2F transcription factors, which bind its promoter and are in turn targeted by its miRNAs (48, 49). In epithelial cells exposed to LPS, miR-17∼92 cluster is transactivated by the NF-κB subunit p65 (50), while live bacteria have been reported to repress it (51), indicating that its expression responds to inflammatory signaling and to infection. Whether such a cluster operates as a unit during bacterial infection has not been addressed so far.

Here, we asked how *S. flexneri* invasion of epithelial cells reshapes the post-transcriptional layer of host gene expression, by measuring the response of the invaded cells separately from that of the bystanders, and by distinguishing the transcripts already present at the time of invasion from those made afterwards. We took advantage of orthogonal organic phase separation (OOPS) (52) to identify the changes in protein–RNA interaction which follow infection, and of a complementary transcriptomic approach combining cell sorting with the metabolic labeling of nascent RNA (53) to distinguish, in invaded and in bystander cell, the transcripts present before infection from those transcribed after it. We reveal that invasion reduces the association of a large portion of the host proteome with RNA, including factors of the miRNA pathway, and stabilizes pre-existing transcripts enriched in miR-17∼92 targets. We show that MIR17HG is transcriptionally repressed in invaded cells, that the activity of the cluster falls and that perturbing it in either direction changes the outcome of infection. Examining the post-transcriptional layer thus uncovers a host response built on miRNA activity, in which the invaded cell lowers miR-17∼92 activity and thereby restricts *S. flexneri*, in part by relieving the repression of cell-autonomous defenses.

## RESULTS

### *Shigella flexneri* infection reduces host RNA-protein associations without changing protein abundance

To identify the proteins associated with RNA during infection, we used orthogonal organic phase separation (OOPS)(52), which recovers proteins crosslinked to RNA irrespective of polyadenylation and therefore reports on lncRNAs, pre-mRNAs and bacterial RNAs as well as on mRNAs. HCT-8 cells, a permissive model widely used for *S. flexneri* studies *in vitro* (43, 54), were infected with *Shigella flexneri 2a* expressing GFP (Sf2a-GFP) at MOI 200 in order to maximize the proportion of invaded cells, and OOPS was performed on the cytosolic fraction after removal of intact bacteria and debris (Figure 1A; Figure S1A). The RBP enrichment was validated by western blot (Figure 1B). PTBP1 and FUS were recovered in the RBP fraction whereas α-tubulin and β-actin were not. Histone H3 and the bacterial protein RecA remained in the pellet, confirming that the cytosolic extract was free of nuclear and bacterial material. Equal protein amounts were analyzed by mass-spectrometry for every sample (Figure 1C; Tables S1, S2).

**Figure 1:**
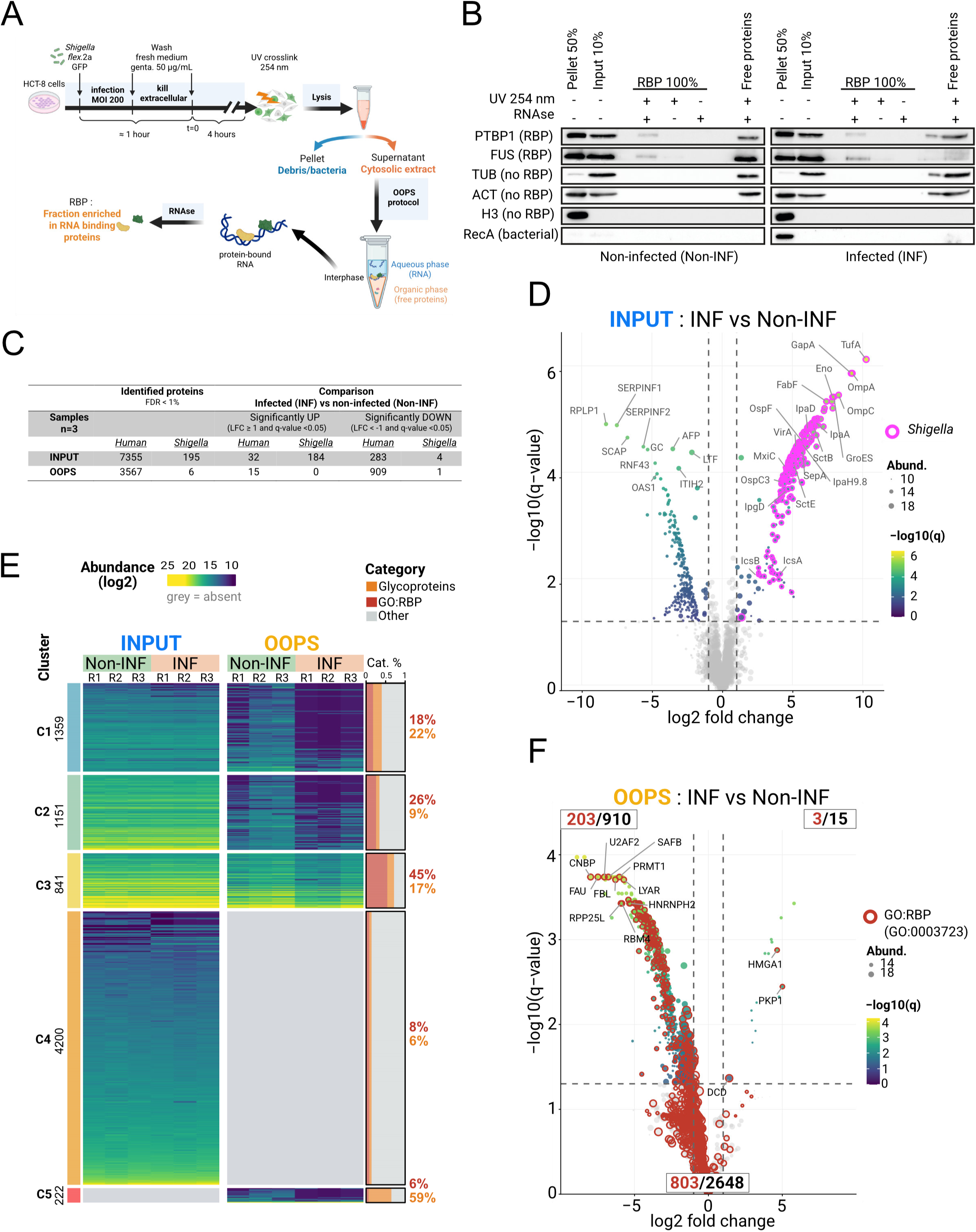
Proteomic analysis of RNA-associated proteins in S. flexneri infected HCT-8 cells. **A** – Schematic representation of the OOPS experimental setup, as described in the Materials and Methods. **B –** Western blot detection of the RNA-binding proteins PTBP1 and FUS, the non-RNA-binding proteins TUB (α-tubulin) and ACT (β-actin), the nuclear protein H3 (histone H3) and the bacterial protein RecA, in the pellet, input, RBP (OOPS-enriched) and free protein fractions, in infected (INF) and non-infected (non-INF) conditions. RNase and UV treatments are indicated for each sample. The relative amount loaded is given as a percentage. **C –** Table summarizing protein identification by mass spectrometry and the pairwise comparison of protein abundance between INF and non-INF samples in the INPUT and OOPS fractions. The total numbers of human and S. flexneri proteins identified with DIA-NN (FDR < 1%) are indicated for both conditions and both fractions. The significance threshold was set to |log_2_ fold change (LFC)| ≥ 1 with a q-value < 0.05. **D –** Volcano plot of log_2_ fold change (x-axis) against −log_10_(q-value, Benjamini–Hochberg adjusted) (y-axis) for INPUT proteins in INF versus non-INF samples (Table S1). Each dot represents one protein, with dot size proportional to the median log_2_ abundance across all observed replicates. Significantly regulated proteins (q < 0.05 and |LFC| ≥ 1) are colored by −log_10_(q-value) according to the indicated color scale (yellow, most significant); non-significant proteins are shown in gray. Open pink circles indicate significantly enriched S. flexneri proteins. Labeled proteins are the most significantly regulated proteins in each direction, together with significantly up-regulated secreted S. flexneri proteins. Dashed lines indicate the significance thresholds. **E –** Protein abundance heatmap showing the functional category composition of each cluster. K-means clustering was performed independently within each detection-pattern group, with a total allowance of k = 6 allocated in proportion to group size. Clusters C1–C3 correspond to proteins detected in both protocols, partitioned by abundance and numbered by increasing mean abundance; C4 and C5 correspond to proteins detected only in INPUT or only in OOPS respectively, each forming a single block. GO:RBP (red), proteins annotated as RNA-binding (UniProt GO:0003723); glycoproteins (orange), proteins carrying at least one experimentally annotated glycosylation site (UniProt CARBOHYD feature); other (gray), all remaining detected proteins. Percentages are indicated for each cluster. Replicates are indicated for each sample (R1, R2, R3). Abundance is shown on a continuous color scale (dark purple, low; yellow, high). Gray cells indicate proteins not detected. Abundance values are log_2_-transformed intensities as reported by DIA-NN. **F –** Volcano plots of log_2_ fold change (x-axis) against −log₁₀(q-value, Benjamini–Hochberg adjusted) (y-axis) for OOPS proteins in INF versus non-INF samples (Table S2). Each dot represents one protein, with dot size proportional to the median log_2_ abundance across all observed replicates. Proteins detected in only one condition are included. The undetected condition is set to the lowest intensity measured in that sample, so these proteins carry a fold change and a q-value like the others, their fold change reflecting the distance to the detection floor and being qualitative. Significantly regulated proteins (q < 0.05 and |LFC| ≥ 1) are colored by −log_10_(q-value) according to the indicated color scale (yellow, most significant); non-significant proteins are shown in gray. Open red circles indicate annotated RNA-binding proteins (UniProt GO:0003723). Labeled proteins are the most significantly regulated in each direction. Dashed lines indicate the significance thresholds. The numbers of significantly enriched, significantly depleted and non-significantly changing proteins are indicated, together with the proportion of annotated RNA-binding proteins in each group (red).

We first compared the INPUT proteomes of infected and non-infected cells. We detected 185 *S. flexneri* proteins in infected samples, including the expected secreted effectors, while the host proteome was only modestly affected, with 32 proteins increased and 283 decreased out of 7,355 identified (Figure 1D; Table S1). Most of the decreased proteins were of low abundance and included serum carry-over such as AFP, GC and C3. The distribution of protein abundance was comparable between conditions, and gene set enrichment analysis of the Z-score-ranked INPUT proteomes returned similar Molecular Function terms in both (Figure S2A, B).

Since OOPS also enriches glycoproteins (52), we next verified the composition of the enriched fraction. RNA-binding proteins are abundant in the human cytosol (55) and their median Z-score was already higher than that of the other proteins in the INPUT samples, whereas glycoproteins did not differ from the background. In the OOPS fraction both categories were significantly enriched relative to the other proteins, in infected and in non-infected cells alike (Figure S1B, C), and gene set enrichment analysis confirmed the enrichment of mRNA-binding proteins in both conditions (Figure S2C, D).

The comparison of the OOPS proteomes revealed a strongly asymmetric change (Figure 1C; Table S2). Detection itself was asymmetric, as 1,677 of the 3,567 human proteins recovered in this fraction passed our filtering criteria in non-infected samples only, against 34 in the reverse direction (Table S2). Differential analysis identified 910 proteins significantly depleted in infected cells against 15 enriched. Of these 910, 165 were quantified in both conditions and reduced by at least twofold, while 745 were detected in non-infected samples only. For these 745 proteins the undetected condition is replaced by the detection floor, so that their fold change measuring a distance to this floor rather than a ratio between two measured values, and the amplitude of their depletion is qualitative. Since equal protein amounts were analyzed for every sample, the intensities compared here describe the composition of the RNA-bound fraction rather than its absolute yield, and the depletion is to be read as a relative one. This loss is nevertheless selective. Ribosomal proteins, strongly enriched in the OOPS fraction (Figure S2C and D), provide an internal control: only 9 of the 74 cytosolic ribosomal proteins recovered (GO:0003735) were significantly depleted upon infection (Table S2), a rate of 12.2% against 25.8% for the rest of the dataset. Importantly, no *S. flexneri* protein was significantly enriched in the infected OOPS fraction (Figure S1D).

K-means clustering separated the proteins detected only in INPUT, which contained few RNA-binding proteins and few glycoproteins, from those detected only in OOPS, which were strongly enriched in glycoproteins (Figure 1E). Among the 910 depleted proteins, 203 (22%) are annotated as RNA-binding (Figure 1F; Table S2). These include components of the miRNA pathway (AGO1, TARBP2, DGCR8, UBR5), RNA decay (GTPBP1, ERI1, DIS3L2, XRN1, UPF2, SMG6, EDC3, MEX3D, EXOSC2, ZCCHC8), RNA processing and modification (TUT1, YTHDC1, ALKBH5), splicing (RBM4, RBM5, RBM25, RBM39) and innate immunity (OAS3, IFIT5, EIF2AK2), as well as factors involved in translation initiation and translational control, such as EIF3C, EIF4ENIF1 and EIF2AK4. Among the 15 enriched proteins, only DCD, HMGA1 and PKP1 were annotated as RNA-binding proteins (Figure 1F). Importantly, this loss of RNA association is not explained by changes in protein abundance, since only 32 of the 910 depleted proteins are also among the 283 proteins reduced in the INPUT proteome, and a single one of them, MSI1, is annotated as RNA-binding (Figure S1E; Tables S1, S2).

Overall, these data indicate that *S. flexneri* infection reshapes the RNA-bound proteome of the host cell, depleting a large part of it without substantially changing protein abundance. Since the affected proteins include components of the miRNA and RNA decay machineries (Figure S3), we next asked whether the fate of host transcripts is altered in invaded cells.

### Sorting invaded cells from bystanders allows metabolic RNA labeling in each population

Bulk measurements of infected monolayers average the cells which harbor bacteria with the neighboring cells which have only contacted extracellular bacteria or responded to paracrine signals. To resolve these states, we sorted *Shigella*-invaded (GFP+) cells from bystanders (GFP−) within the same monolayer, the bystander fraction spanning the full range of non-invaded responses rather than a single defined state. In parallel, we introduced a temporal dimension by labeling nascent RNA with 4-thiouridine (4sU), followed by alkylation and sequencing (SLAM-seq)(53, 56), so that labeled positions are read as thymidine-to-cytosine (T→C) conversions. HCT-8 cells were infected with Sf2a-GFP at MOI 40, chosen to yield sufficient invaded cells for sorting, and labeled with 100 µM 4sU for 4 h, a window long enough to label a substantial fraction of the transcriptome while remaining within a period of infection which precedes extensive cell death (43) (Figure 2A).

**Figure 2:**
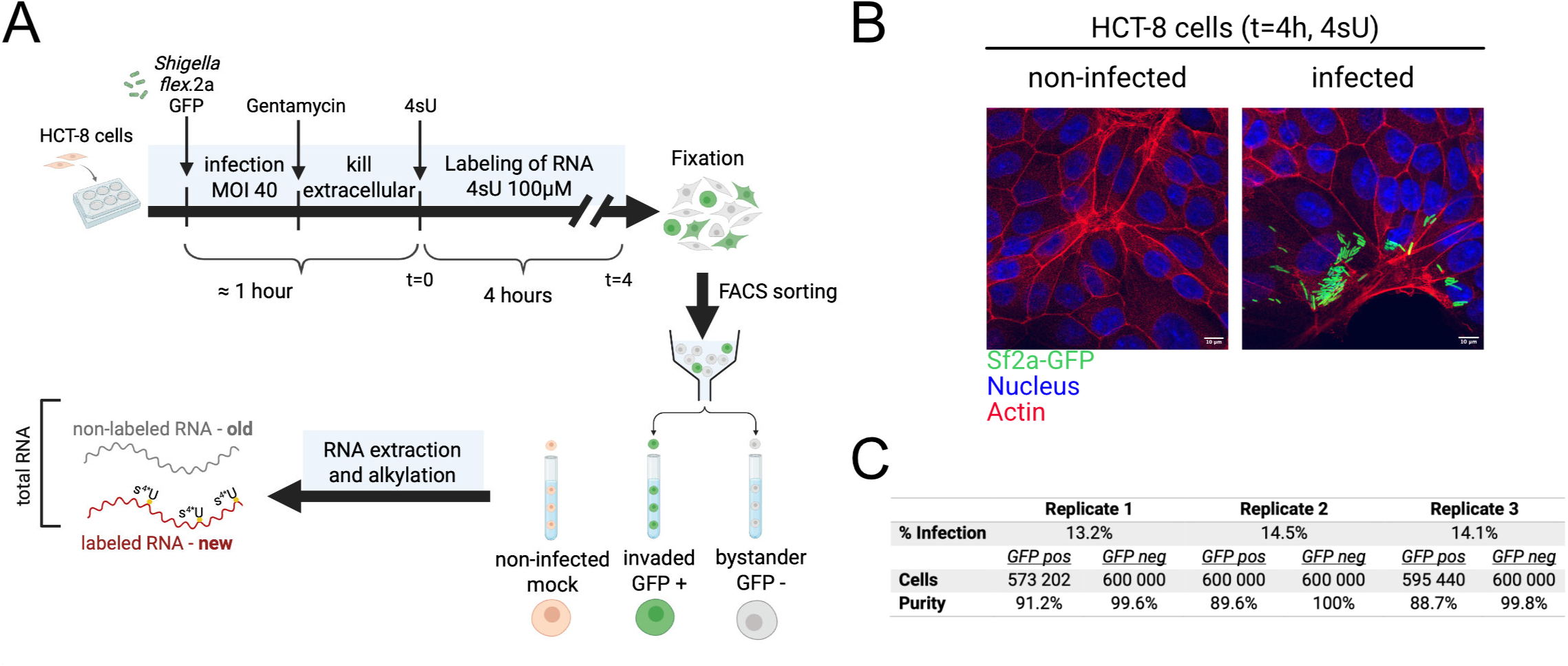
Metabolic labeling and cell sorting of S. flexneri infected HCT-8 cells. **A** – Schematic representation of the experimental workflow. Nascent RNA from Shigella-infected HCT-8 cells was metabolically labeled. A GFP-expressing Shigella flexneri 2a strain (Sf2a-GFP) was used to infect HCT-8 colonic epithelial cells at a multiplicity of infection (MOI) of 40, as described in the Materials and Methods. Gentamicin was maintained in the medium to kill extracellular bacteria, and 4-thiouridine (4sU) was added at t = 0 to label nascent RNA for 4 h before fixation. GFP-positive (GFP+) invaded cells and GFP-negative (GFP−) bystander cells were separated by fluorescence-activated cell sorting. Total RNA (4sU-labeled and non-labeled) was extracted from each sample and alkylated prior to sequencing library preparation. **B –** Representative confocal microscopy images of non-infected and Shigella-infected HCT-8 cells (MOI 40) after 4 h of 4sU labeling (t = 4 h). S. flexneri expresses GFP (Sf2a-GFP, green), nuclei are stained with Hoechst (blue) and actin with phalloidin (red). Scale bar, 10 µm. **C –** Table summarizing the cell sorting statistics for three biological replicate samples.

We first verified that 4sU was tolerated and did not interfere with infection. Treatment for 4 h produced no detectable change in cell morphology (Figure 2B; Figure S4A), and although intracellular bacteria appeared slightly elongated in its presence, as expected from the known effect of 4sU on bacterial viability (57, 58), invasion was not detectably affected (Figure S4B). Three independent experiments yielded approximately 600,000 cells per condition with post-sort purities between 88% and 100% (Figure 2C; Figure S4C), and non-infected cells were labeled in parallel. The 4sU incorporation, the efficiency of the alkylation reaction and RNA integrity were verified for every sample (Figure S5). Rather than sequencing only the 31 ends of polyadenylated transcripts, as is common for SLAM-seq, we sequenced full-length transcripts after ribosomal RNA depletion in order to capture non-polyadenylated RNAs.

Reads were aligned on human genome with HISAT-3N and assigned to newly synthesized, pre-existing or total RNA in non-infected, invaded and bystander cells (Figure S6A). Library quality, mismatch profiles and replicate clustering were as expected (Figure S6B–E), the T→C conversion rate in newly synthesized RNA was approximately 100-fold above the background rate measured in pre-existing RNA (Figure S6F, G), and the inferred proportion of newly synthesized RNA ranged from 32% to 42% (Figure S6H, I).

Overall, these controls establish that the sorting and the metabolic labeling performed as intended in the three populations, and that the resulting datasets are suitable for quantitative analysis.

### Invaded and bystander cells share an inflammatory signature of different amplitude

We first examined the steady-state levels of protein-coding transcripts. In invaded cells, 592 genes were up-regulated and 163 down-regulated relative to non-infected cells (Figure 3A; Table S3), the former associated with immune response pathways and the latter with translation and oxidative phosphorylation (Figure 3B). In bystander cells the response was much smaller, with 54 genes up-regulated and one down-regulated (Figure 3C; Table S4). Gene set enrichment analysis, which considers the whole ranked transcriptome rather than only the genes passing a significance threshold, nevertheless revealed the same pattern (Figure 3D). The same transcriptional program is therefore engaged in both populations, with a markedly lower amplitude in bystanders.

**Figure 3:**
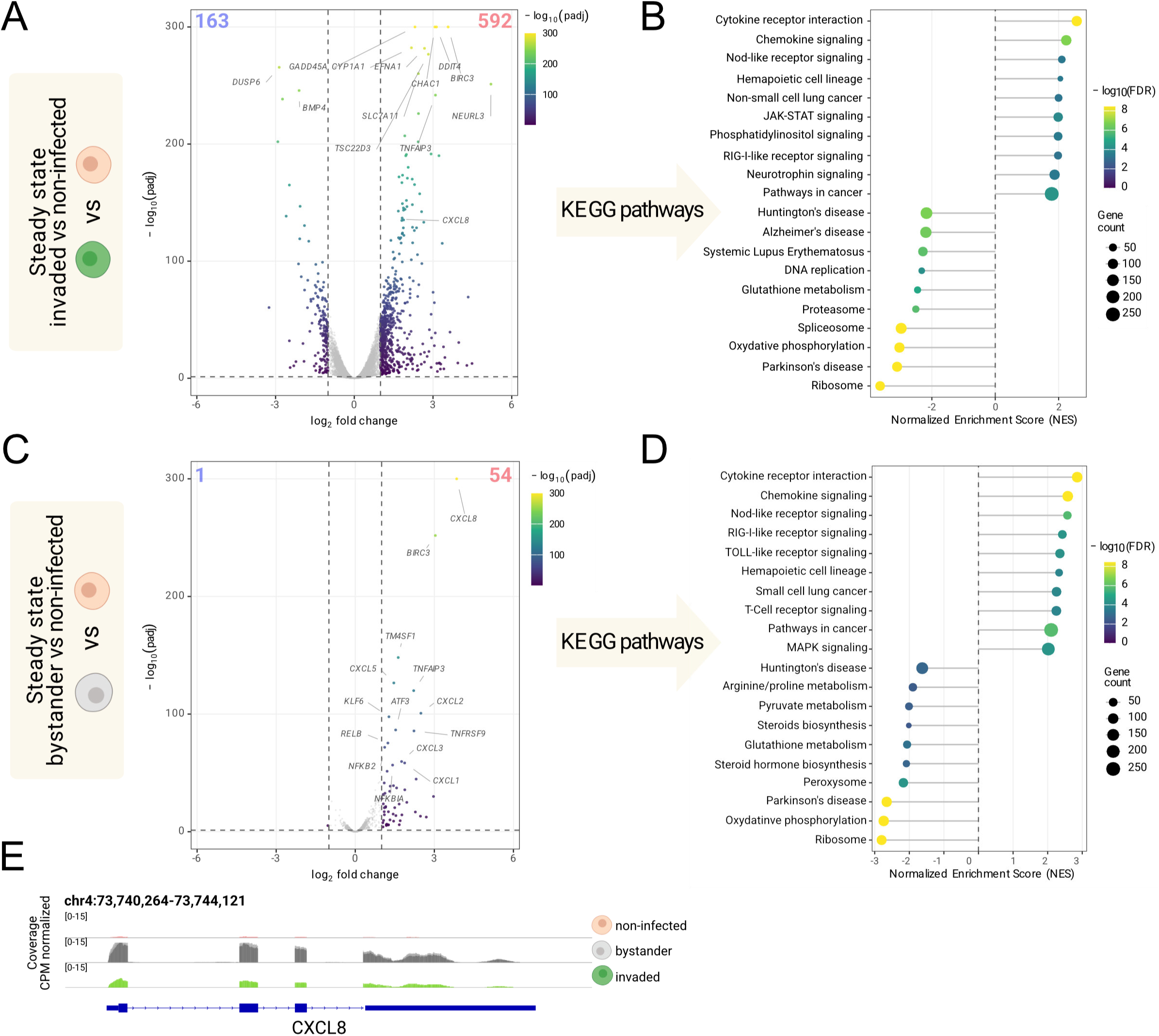
Steady-state protein-coding transcriptome profiling of S. flexneri-invaded and bystander cells. **A, C** – Volcano plots of pairwise comparisons of total RNA: invaded versus non-infected cells (A) and bystander versus non-infected cells (C) (Tables S3, S4). Each point represents one gene. Dashed lines indicate the significance (adjusted p-value (padj) = 0.05) and effect-size (|log_2_FC| = 1) thresholds. Significant genes are colored by −log_10_ (padj) according to the indicated color scale (dark, lower significance; bright, higher significance); non-significant genes are shown in gray. Axes are capped at |log₂FC| = 6 and −log_10_ (padj) = 300. Representative significant genes are labeled, and the numbers of up-regulated (red) and down-regulated (blue) genes are indicated. **B, D –** Gene set enrichment analysis (GSEA) of each total RNA pairwise comparison against the KEGG pathway gene set collection (MSigDB). Lollipop plots show the top 10 significantly enriched (NES > 0) and depleted (NES < 0) gene sets (FDR < 0.05). Dot color represents −log₁₀(FDR) on the indicated color scale; dot size encodes the number of genes contributing to the enrichment. The dashed vertical line at NES = 0 separates enriched from depleted gene sets. **E –** IGV genome browser view of normalized total read coverage, in counts per million (CPM), across the CXCL8 (IL8) gene in non-infected, bystander and invaded cells. Triplicate tracks are overlaid for each condition.

Since our interest lies in the impact of intracellular *S. flexneri*, we compared invaded cells directly with bystanders, which subtracts the changes driven by extracellular bacteria and by paracrine signaling. This comparison identified 300 up-regulated genes, enriched in mTOR and phosphoinositide signaling with DDIT4, ULK1, VEGFA, RICTOR, PIK3R1, ITPR1 and INPP5J among the leading-edge genes, and 107 down-regulated genes related to translation, splicing and oxidative phosphorylation (Figure S7; Table S5). At the *CXCL8* locus (encoding IL-8, a major pro-inflammatory cytokine), induction was observed in both populations but with a significantly lower normalized coverage in invaded cells (Figure 3E), consistent with the inhibition of MAPK and NF-κB signaling by *S. flexneri* effectors (59, 60).

Among long non-coding RNAs, 41 were up-regulated and 35 down-regulated in invaded cells relative to non-infected cells, the latter including *MIR17HG*, the host gene of the miR-17∼92 cluster (Figure S8A; Table S6), while bystanders showed only six up-regulated lncRNAs (Figure S8B; Table S7). The direct comparison identified 14 up-regulated and 44 down-regulated lncRNAs (Figure S8C; Table S8), among which *MIR17HG* was the most strongly affected. *MIR17HG* is therefore reduced specifically in invaded cells, relative both to non-infected cells and to bystanders of the same monolayer.

All of these comparisons rest on steady-state abundance, which cannot distinguish a change in transcription from a change in stability. We therefore used the invaded-versus-bystander comparison for the remainder of this study and turned to the labelled and unlabeled fractions.

### Invaded cells show a specific change in RNA turnover, dominated by the stabilization of pre-existing transcripts

The steady-state mRNA pool comprises both pre-existing transcripts and newly synthesized RNA. Metabolic labeling allowed us to separate these two fractions, hereafter referred to as old (unlabeled) and new (labeled) RNA, respectively. We analyzed the changes in old and new RNA in parallel with the change in the old:new ratio, estimated as the fraction × condition interaction term of a single DESeq2 model (Figure 4A), and classified the transcripts with a hierarchical, stability-first scheme (Figure S9A). A transcript was considered stabilized or destabilized when the interaction term changed significantly and the old RNA fraction changed significantly in the concordant direction, so that destabilization is accompanied by an actual loss of pre-existing molecules.

**Figure 4:**
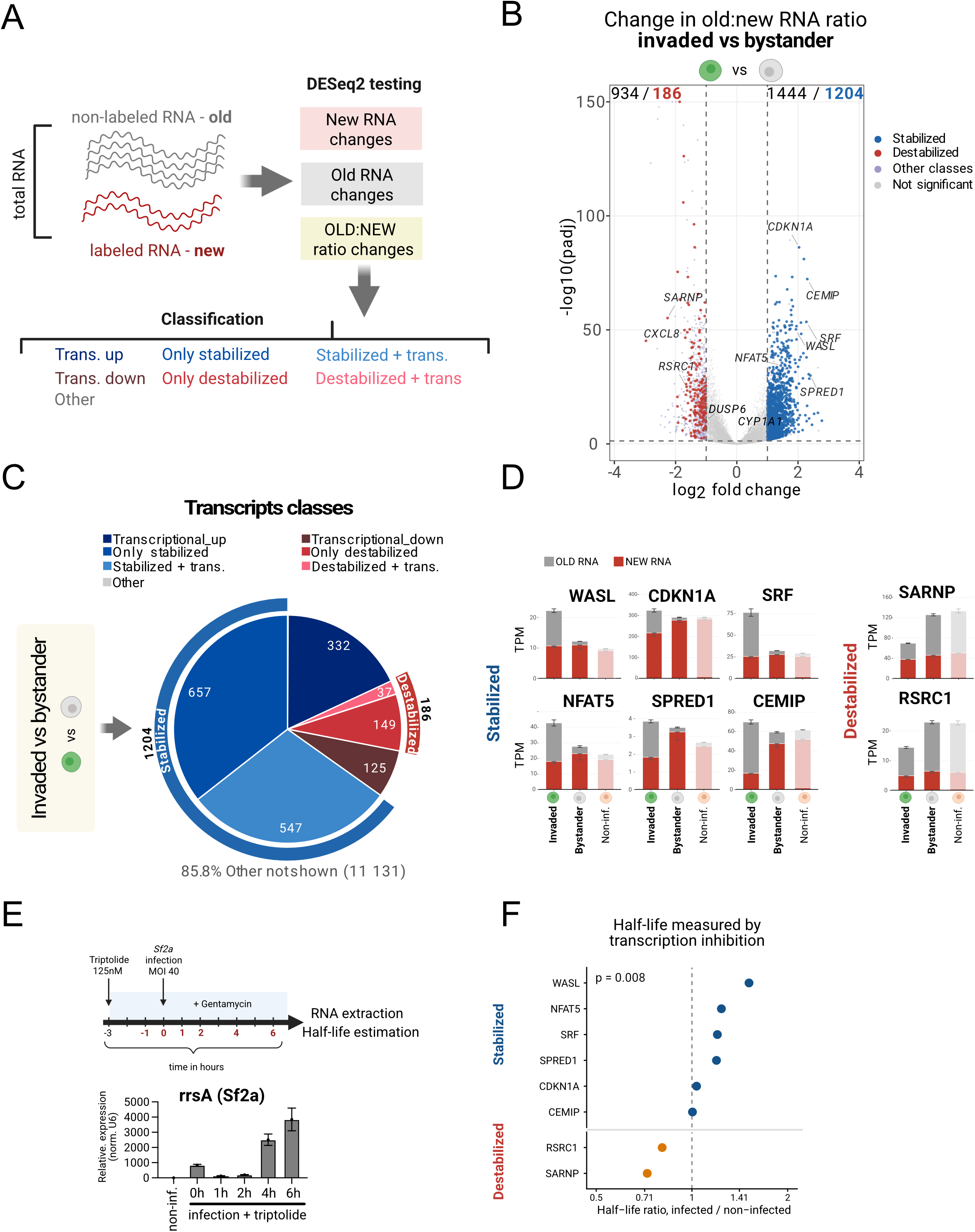
Comparison of labeled and non-labeled RNA in protein-coding transcriptome of S. flexneri-invaded versus bystander cells. **A** – Scheme depicting the strategy used to classify transcripts according to changes in expression in newly synthesized (NEW) RNA, pre-existing (OLD) RNA, and in the OLD:NEW RNA ratio (obtained from the interaction term of a DESeq2 model), all tested using DESeq2 (Figure S9A). **B –** Volcano plot of the change in old:new RNA ratio (invaded versus bystander; Table S5), obtained using the fraction × condition interaction term from DESeq2 (design ∼ replicate + fraction + condition + fraction:condition). The x-axis shows the change in the log₂ old:new RNA ratio between conditions (apeglm-shrunken); positive values indicate increased stability. Significance was determined from the unshrunken model (padj < 0.05, |log_2_FC| ≥ 1). Representative stabilized, destabilized, transcriptionally up-regulated and down-regulated transcripts are labeled. Significant genes classified as stabilized (stabilized and stabilized with transcription classes) are colored in blue, classified as destabilized (destabilized and destabilized with transcription classes) in red, all the other classes in lavender; non-significant genes are shown in gray. The y-axis is capped at −log_10_(padj) = 150. The numbers of genes with significantly increased (right) and decreased (left) old:new ratios are indicated in black; the numbers of genes in the stabilized (blue) and destabilized (red) categories are indicated. **C –** Pie charts showing the number of genes assigned to each class according to the classification hierarchy (Figure S9A), for invaded and bystander cells. Each category is shown in a different color; non-significant genes and those falling into the “other” category are not shown. **D –** Stacked bar plots showing gene expression abundance (TPM) calculated from the old (gray) and new (red) RNA fractions (Table S9) for invaded, bystander and non-infected cells. Bars show the mean of three replicates and error bars the standard deviation. Representative genes from the stabilized and destabilized categories are shown. **E –** Upper panel, scheme of the experimental timeline for infection of HCT-8 cells with Sf2a-GFP (*Shigella flexneri 2a* expressing GFP) at MOI 40 in the presence of 125 nM triptolide (eukaryotic RNA polymerase II inhibitor). Lower panel, relative expression of the *Shigella flexneri 2a* rrsA gene, measured by RT-qPCR in total RNA from non-infected cells and from infected cells at the indicated time points in the presence of triptolide, used as a proxy for bacterial load. Expression is normalized to eukaryotic U6 RNA levels. Error bars represent the standard deviation of three replicate measurements. **F –** Ratio of the estimated half-lives measured in infected and in non-infected cultures, for six transcripts classified as stabilized and two classified as destabilized by metabolic labeling. Half-lives were estimated from the time courses shown in Figure S9F by one-phase decay non-linear regression, with Y0 constrained to 1, the plateau constrained to 0, weighting by 1/Y², and the three replicate values of each time point fitted as individual points. The dashed line indicates the absence of change and the horizontal line the geometric mean of each class. The two classes were compared by unpaired t-test on the log-transformed ratios. Since the cultures are unsorted, invaded cells represent a minority of the infected sample and the ratios underestimate the changes occurring in them.

Comparing invaded with bystander cells, 1,444 transcripts showed a significantly increased old:new ratio and 934 a decreased one (Figure 4B; Table S5). Applying the hierarchy assigned 1,204 transcripts as stabilized, 547 of them with a transcriptional contribution, and 186 as destabilized, 37 with a transcriptional contribution (Figure 4C; Figure S9B, C). The response is therefore strongly asymmetric and dominated by the transcripts whose pre-existing pool accumulates in invaded cells. Interestingly, the same analysis applied to long non-coding RNAs revealed almost no change in turnover, with only two transcripts stabilized and four destabilized, MIR17HG being among neither (Table S8). The reduction of *MIR17HG* in invaded cells therefore reflects a change in synthesis rather than in turnover.

This is apparent at the level of individual genes. For stabilized transcripts such as *WASL*, *CDKN1A*, *SRF*, *NFAT5*, *SPRED1* and *CEMIP*, total abundance is comparable between non-infected and bystander cells while invaded cells accumulate the old RNA fraction, and the destabilized transcripts *SARNP* and *RSRC1* behave in the opposite way (Figure 4D; Table S9). Transcripts classified as transcriptionally regulated, such as *DUSP8*, *CYP1A1* and *CXCL8*, show their principal change in the newly synthesized fraction (Figure S9D). Over-representation analysis returned terms related to the regulation of gene expression for the stabilized set and to mitochondrial functions for the destabilized set (Figure S9E).

To independently test these inferences, we inhibited transcription with triptolide (61) and monitored RNA decay during infection (Figure 4E). Bacterial RNA levels, measured by *rrsA*, continued to increase, confirming that the drug does not affect *S. flexneri*. Unlike SLAM-seq, this assay was performed on an unsorted population at MOI 40, where invaded cells account for only 10–20% of the culture, diluting infection-specific effects.

We estimated the half-lives of six transcripts classified as stabilized and two classified as destabilized, and calculated the ratio of their half-lives in infected versus non-infected cultures (Figure 4F, Figure S9F, G). Despite this dilution, all eight transcripts changed in the direction predicted by metabolic labeling, with a clear significant separation between stabilized and destabilized transcripts. These half-life estimates remain approximate, as the longest-lived transcripts decayed too little within the six-hour assay to be measured precisely. Thus, transcription inhibition independently reproduced the metabolic-labeling classification, although the magnitude of the changes was intrinsically underestimated.

Overall, these data identify changes in RNA turnover specific to invaded cells, dominated by the stabilization of pre-existing transcripts.

### Stabilized transcripts are enriched for miR-17∼92 targets, whose activity is reduced without a loss of mature miRNAs

The predominance of stabilization over destabilization suggested a loss of destabilizing activity in invaded cells. In line with this observation, OOPS analysis revealed a depletion of several miRNA pathway components from the RNA-bound proteome of infected cells, including AGO1, TARBP2, DGCR8 and UBR5, as well as proteins involved in miRNA-mediated mRNA decay (XRN1, EIF4ENIF1 and EDC3) and miRNA turnover (DIS3L2) (Figure S3, Table S2). Since a reduction of miRNA activity would de-repress and stabilize target transcripts, we asked whether the stabilized transcripts were enriched in specific miRNA targets.

Target enrichment analysis of the 1,204 stabilized transcripts against miRTarBase identified ten miRNAs with more than 100 target interactions each (Figure 5A). All of them share their seed with miRNAs of the miR-17∼92 cluster (Figure 5B; Figure S10A) and together they target 315 of the 1,204 stabilized transcripts (Table S13). The same enrichment was obtained using TargetScan-predicted targets (Table S14), indicating that the association with the miR-17∼92 cluster is not specific to the experimentally documented interactions in miRTarBase.

**Figure 5:**
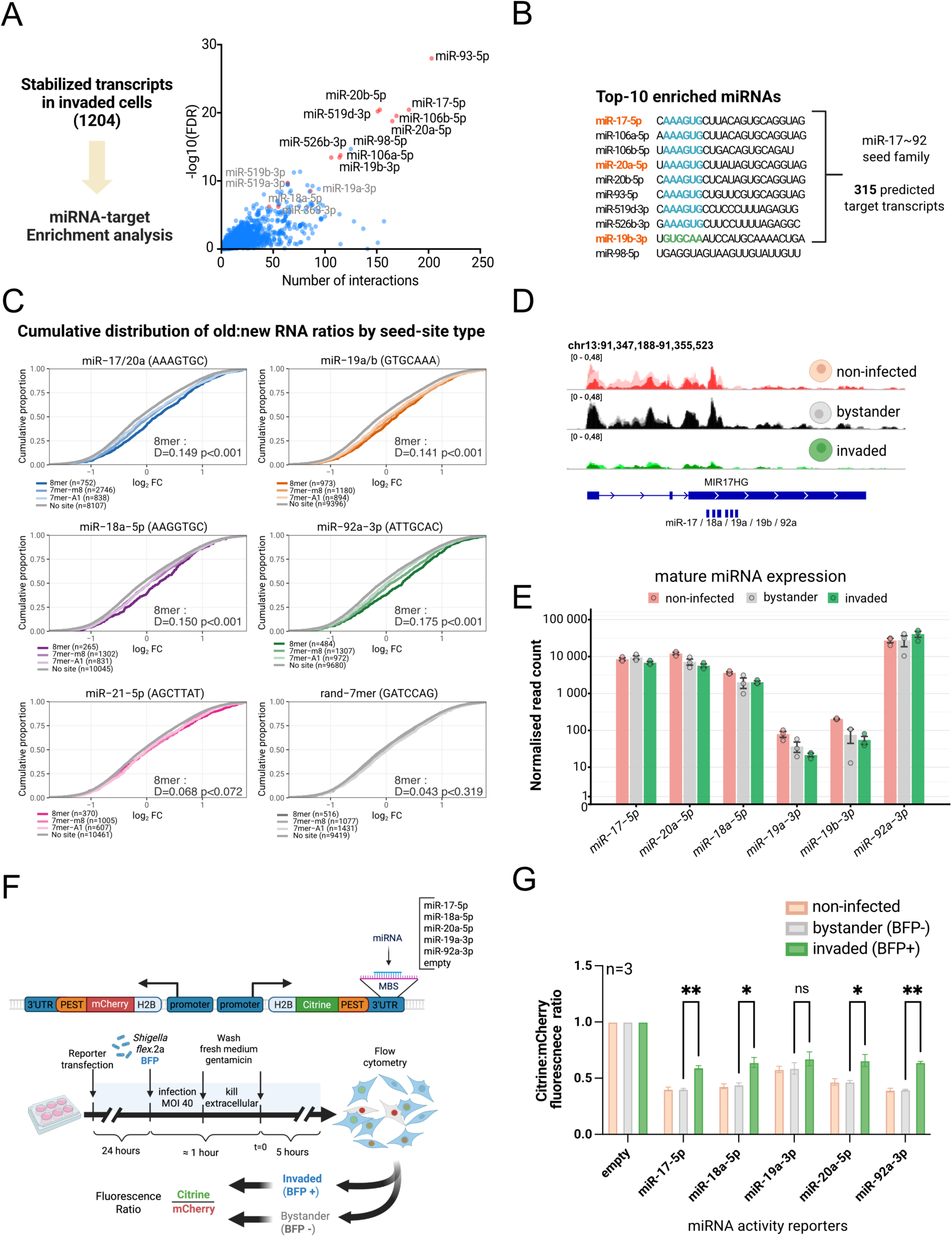
miRNA target enrichment among transcripts stabilized in S. flexneri-invaded cells, and expression and activity of the miR-17∼92 cluster. **A** – Scatter plot of the miRNA-target enrichment analysis performed on the list of transcripts stabilized in S. flexneri-invaded cells relative to bystander cells, using MIENTURNET. For each miRNA in the miRTarBase database, a hypergeometric test was used to assess the significance of the enrichment of its targets in the input list, requiring a minimum of 2 interactions; miRNAs were ranked by FDR. The x-axis shows the number of miRNA-target interactions and the y-axis the p-values adjusted for multiple testing by the Benjamini–Hochberg procedure (false discovery rate, FDR). miRNAs whose seed belongs to one of the miR-17∼92 seed families are shown in red, including those encoded by paralogous clusters. Selected and top-enriched miRNAs are labelled. **B –** The 10 top-ranked miRNAs from the enrichment analysis. The sequence of each miRNA is given, with seed sequences colour-coded by family. miRNAs encoded by the miR-17∼92 cluster itself are indicated in orange. **C –** Empirical cumulative distribution functions (ECDF) of the shrunken log_2_ old:new RNA ratio (invaded versus bystander cells) for expressed protein-coding transcripts, stratified by seed-site type in their 31UTR: 8mer (dark), 7mer-m8 (medium), 7mer-A1 (light) or no site (gray). Sites were assigned hierarchically and are mutually exclusive (8mer > 7mer-m8 > 7mer-A1), and the number of transcripts in each group is indicated. Each panel corresponds to one miR-17∼92 seed family (miR-17/20a, miR-19a/b, miR-18a-5p, miR-92a-3p) or to a control: miR-21-5p, expressed in HCT-8 cells, and GAUCCAG, a random heptamer treated as a seed sequence. The Kolmogorov–Smirnov statistic (D) and p-value from a two-sided test against the no-site class are indicated for each site type. **D –** IGV genome browser view of normalized total read coverage, in counts per million (CPM), across the MIR17HG gene encoding miR-17∼92 in non-infected, bystander and invaded cells. Triplicate tracks are overlaid for each condition. **E –** Bar charts showing the mean normalized expression of miR-17∼92 guide-strand miRNAs (Table S11). For each miRNA, bars represent the mean DESeq2 size-factor-normalized read count across biological replicates (n = 3) in non-infected (red), bystander (gray) and invaded (green) cells. Error bars represent the standard error of the mean (SEM), and individual replicate values are overlaid as dots. **F –** Schematic of the miRNA activity reporter assay. Upper panel, the two reporter genes of the pNG161 plasmid: two PGK promoters in opposite orientations drive mCherry and Citrine, each fused to histone H2B (N-terminal) and a PEST destabilization sequence (C-terminal). The mCherry 31UTR contains no miRNA binding site (MBS), whereas the Citrine 31UTR contains an MBS perfectly complementary to a single miR-17∼92 miRNA (miR-17-5p, miR-18a-5p, miR-19a-3p, miR-20a-5p or miR-92a-3p), or no MBS (empty control). Lower panel, experimental workflow, as described in the Materials and Methods. Reporter-transfected cells were infected with *Shigella* flexneri 2a expressing BFP (Sf2a-BFP), and the Citrine:mCherry ratio was calculated for each invaded (BFP+) and bystander (BFP−) cell (Figure S11C). **G –** Geometric mean of the Citrine:mCherry ratios in non-infected (red), bystander (gray) and invaded (green) cells for each reporter construct, normalized to the empty control vector (non-normalized ratios, Figure S11D). Error bars represent the standard deviation of three replicate experiments. Significance was tested by repeated-measures two-way ANOVA followed by Šidák’s multiple comparison test against bystander cells (*p < 0.05; **p < 0.01; ***p < 0.001; ns, not significant).

These analyses rely on curated or predicted annotations and on a thresholded gene list. To test the association transcriptome-wide and independently of any target database, we examined the distribution of the old:new ratio across all expressed protein-coding transcripts, grouped by the type of seed match present in their 31UTR (Figure 5C). For each of the four miR-17∼92 seed families, the transcripts carrying a seed match were shifted towards higher old:new ratios than those without one and the magnitude of the shift scaled with the predicted strength of the site. The control seeds behaved differently. miR-21-5p, which is expressed in HCT-8 cells and unaffected in invaded versus bystander cells, gave a smaller and non-significant shift and a random heptamer gave none, neither of them increasing with site strength. Transcripts bearing miR-17∼92 seed matches are therefore preferentially stabilized in invaded cells, in proportion to the predicted strength of the site. The same seeds are encoded by paralogous clusters, none of which contributes here. The placenta-specific C19MC cluster (miR-512-527) and the miR-106a-363 host gene are not expressed in our data (Figure S10D, E), while the miR-106b-25 host gene is expressed but unaffected by infection (Figure S10F). Since miR-17-5p, miR-20a-5p, miR-20b-5p, miR-106a-5p and miR-106b-5p differ by only one to three nucleotides, a seed-based analysis cannot by itself assign the enrichment to a given locus. The enrichment is therefore attributable to the miR-17∼92 cluster, the only one of these loci to be down-regulated specifically in invaded cells (Figure 5D).

To measure mature miRNA levels in the same populations, we performed small RNA sequencing on RNA from sorted cells, using stringent mapping with no mismatches allowed to avoid misassignment between these near-identical sequences (Table S10). Surprisingly, and despite the reduction of *MIR17HG*, mature miR-17∼92 miRNAs were globally unchanged in invaded relative to bystander cells (Figure 5E; Table S12), although miR-20a-5p, miR-19a-3p and miR-19b-3p were slightly reduced relative to non-infected cells (Figure S10G, H). Northern blotting of bulk infected cultures over 6 h likewise showed no apparent decrease (Figure S10I), and the miRNAs of the miR-106b-25 cluster varied in none of the comparisons (Figure S10J).

Since infection altered the association of miRNA pathway proteins with RNA (Figure S3) without changing their abundance (Figure S11A), we asked whether the activity of miR-17∼92, rather than its abundance, is affected in invaded cells. To measure activity of individual miRNAs of the cluster in single cells, we adapted the bidirectional dual-fluorescence reporter of (62), destabilizing both fluorescent proteins with PEST sequences in order to increase the sensitivity within the time frame of infection (Figure 5F). Activity is read as a reduction of the Citrine:mCherry ratio, mCherry providing the internal normalization, and the reporter was validated with miRNA inhibitors (Figure S11B). Relative to bystander cells, the ratio increased significantly in invaded cells for miR-17-5p, miR-18a-5p, miR-20a-5p and miR-92a-3p, indicating a reduced activity, while no change was observed for the empty reporter (Figure 5G; Figure S11C, D). For miR-19a-3p the ratio shifted in the same direction without reaching significance. This miRNA is the least abundant of the cluster in these cells (Figure 5E) and its reporter the least repressed at baseline, reaching only about twofold relative to the empty control, which limits the dynamic range available to detect a change.

Overall, these data show that the transcripts targeted by miR-17∼92 are enriched among those stabilized in invaded cells, and that the activity of these miRNAs is reduced without a corresponding change in their abundance. Since the stabilization is enriched for the seed families of a single cluster and the abundance of the miRNA pathway proteins is unchanged, the miRNA pathway is not generally impaired. This reduction of activity occurs alongside the transcriptional repression of *MIR17HG*, indicating that miR-17∼92 is restrained at two distinct levels in *Shigella*-invaded cells.

### Transcriptional activation of MIR17HG increases infection

The transcriptional repression of *MIR17HG* in invaded cells suggests that its down-regulation is part of the host response to invasion. To test the consequence of this repression, we reversed this transcriptional arm by CRISPR activation. HCT-8 cells constitutively expressing the dCas9-SAM system were transduced with two sgRNAs targeting the *MIR17HG* promoter, or with a non-targeting control, and selected as polyclonal populations (Figure 6A; Figure S12A, B). Cells were infected with Sf2a-GFP at MOI 10 and maintained in gentamicin in order to restrict the analysis to intracellular bacteria.

**Figure 6:**
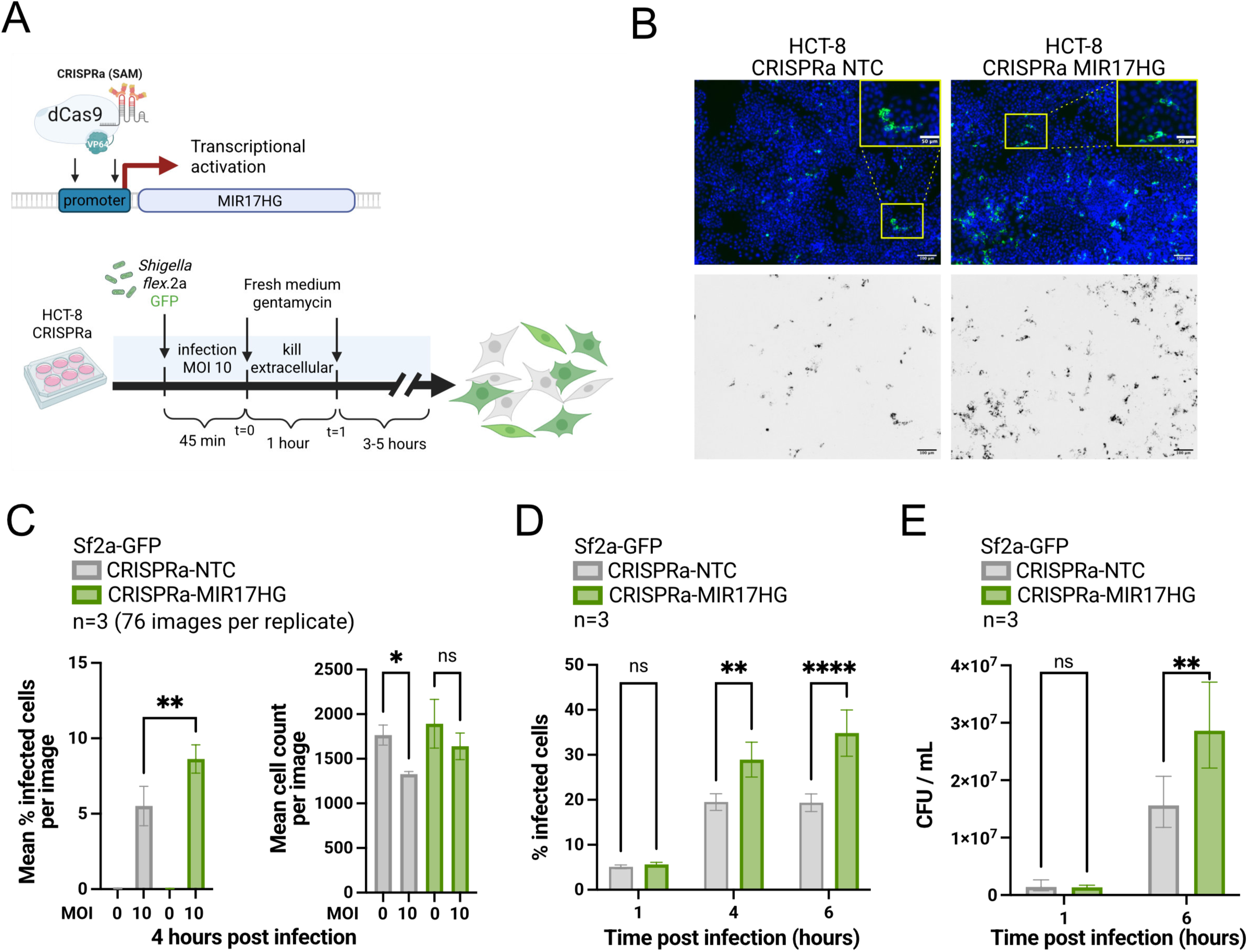
Impact of transcriptional activation of MIR17HG on S. flexneri infection of HCT-8 cells. **A** – Experimental setup for CRISPRa-induced activation of MIR17HG followed by Sf2a-GFP infection. Upper panel, CRISPRa (SAM) targeting of the MIR17HG promoter with two sgRNAs (Table S15). HCT-8 cells stably and constitutively express dCas9-VP64, the PP7-p65-HSF1 transactivator and sgRNAs coupled to a PP7 aptamer. Lower panel, experimental workflow. HCT-8 cells were infected at MOI 10 as described in the Materials and Methods. Time point t=0 corresponds to the medium exchange for medium containing 100 µg/mL gentamicin to kill extracellular bacteria; after 1 h the medium was again exchanged for 10 µg/mL gentamicin and cells were incubated for a further 3 or 5 h. **B –** Representative fluorescence microscopy images of HCT-8 CRISPRa NTC (non-targeting sgRNA) and HCT-8 CRISPRa MIR17HG (sgRNAs targeting the MIR17HG promoter) cells infected with Sf2a-GFP at MOI 10 for 4 h in 12-well plates. Nuclei are stained with DAPI (blue) and Sf2a-GFP is shown in green; the grayscale GFP signal is shown below each image. Scale bar, 100 µm. **C –** Quantification of the percentage of GFP-positive (invaded) cells and cell number from microscopy images of HCT-8 CRISPRa NTC (gray) and HCT-8 CRISPRa MIR17HG (green) cells infected with Sf2a-GFP at MOI 10 for 4 h, or left uninfected (MOI 0). Three independent experiments were analyzed, 75 images per sample and per replicate. The cell number was determined based on nuclei staining and the percentage of invaded cells per image was determined using a CellProfiler pipeline in which each segmented cell overlapping a GFP signal was scored as invaded. Mean values of triplicate experiments are represented. The error bars indicate the standard deviation. Significance was assessed using an ordinary one-way ANOVA followed by Tukey’s multiple comparison test (**p < 0.01;*p < 0.05; ns, not significant). **D –** Percentage of infected HCT-8 CRISPRa NTC (gray) and HCT-8 CRISPRa MIR17HG (green) cells after Sf2a-GFP infection, determined by flow cytometry. Cells were infected in 6-well plates at MOI 10 and collected at 1, 4 and 6 h post-infection, using the gating strategy shown in Figure S12C. Error bars represent the standard deviation of three replicate experiments. Significance was assessed by repeated-measures two-way ANOVA followed by Šidák’s multiple comparison test (**p < 0.01; ****p < 0.0001; ns, not significant). **E –** Gentamicin protection assay on HCT-8 CRISPRa NTC (gray) and CRISPRa MIR17HG (green) cells infected with Sf2a-GFP at MOI 10 for 1 and 6 h. CFU/mL are shown for three independent replicate experiments. Error bars represent the standard deviation. Significance was assessed by repeated-measures two-way ANOVA followed by Šidák’s multiple comparison test (**p < 0.01; ****p < 0.0001; ns, not significant).

Epifluorescence microscopy quantification showed that the proportion of infected cells was significantly higher in CRISPRa-MIR17HG cells than in control cells 4 h after infection (Figure 6B and C). Cell number was reduced in control cells following infection, whereas it did not change significantly in CRISPRa-MIR17HG cells, which could reflect a protection from infection-induced cell death. We next followed the proportion of invaded cells by flow cytometry. At 1 h the two lines were indistinguishable, whereas at 4 h the proportion of infected cells was significantly higher in CRISPRa-MIR17HG cells than in control cells, approximately 30% against 20%, and the difference increased further at 6 h (Figure 6D). The same effect was obtained in cells ectopically expressing the cluster from a doxycycline-inducible promoter (Figure S12D, E). Finally, gentamicin protection assays showed comparable intracellular bacterial counts at 1 h, but approximately 2-fold higher counts at 6 h (Figure 6E).

To delimit the step of infection affected, we performed plaque assays and followed the bacterial replication rate. Plaque area did not differ between the two lines (Figure S12F), indicating that cell-to-cell spread is unaffected. To assess replication we used a *S. flexneri* strain expressing the dsRed-TIMER molecular clock, in which the green:red fluorescence ratio reports the replication speed (63). As control ciprofloxacin shifted the ratio as expected (Figure S12G, H). Infection with Sf2a-TIMER reproduced the infection phenotype (Figure S12I), while the green-to-red ratio remained unchanged at 1, 4 and 6 h (Figure S12J).

Overall, these results indicate that increasing *MIR17HG* expression increases the susceptibility of HCT-8 cells to *S. flexneri*. Since gentamicin prevents new infection from extracellular bacteria, the divergence between 1 h and 6 h reflects the fate of the cells which were already infected rather than additional entry events. The increased number of infected cells and the increased bacterial load are not independent, as the infected cells which persist retain their bacteria, and the two contributions cannot be separated in this assay.

Inhibition or deletion of miR-17∼92 reduces infection and re-expression restores susceptibility to S. flexneri.

To test whether miR-17∼92 activity is required for efficient infection, we transfected HCT-8 cells with inhibitors directed against individual miRNAs of the cluster, or with a non-targeting control, 48 h before infection with Sf2a-GFP at MOI 5 (Figure 7A). Inhibitors against miR-17-5p, miR-18a-5p and miR-20a-5p reduced the proportion of invaded cells at 4 h from approximately 15% to 7 or 8%, whereas inhibitors against miR-19a-3p, miR-19b-3p and miR-92a-3p, and the non-targeting control, had no effect (Figure 7B). No difference was observed at 1 h, indicating that the effect emerges after the earliest phase of infection.

**Figure 7:**
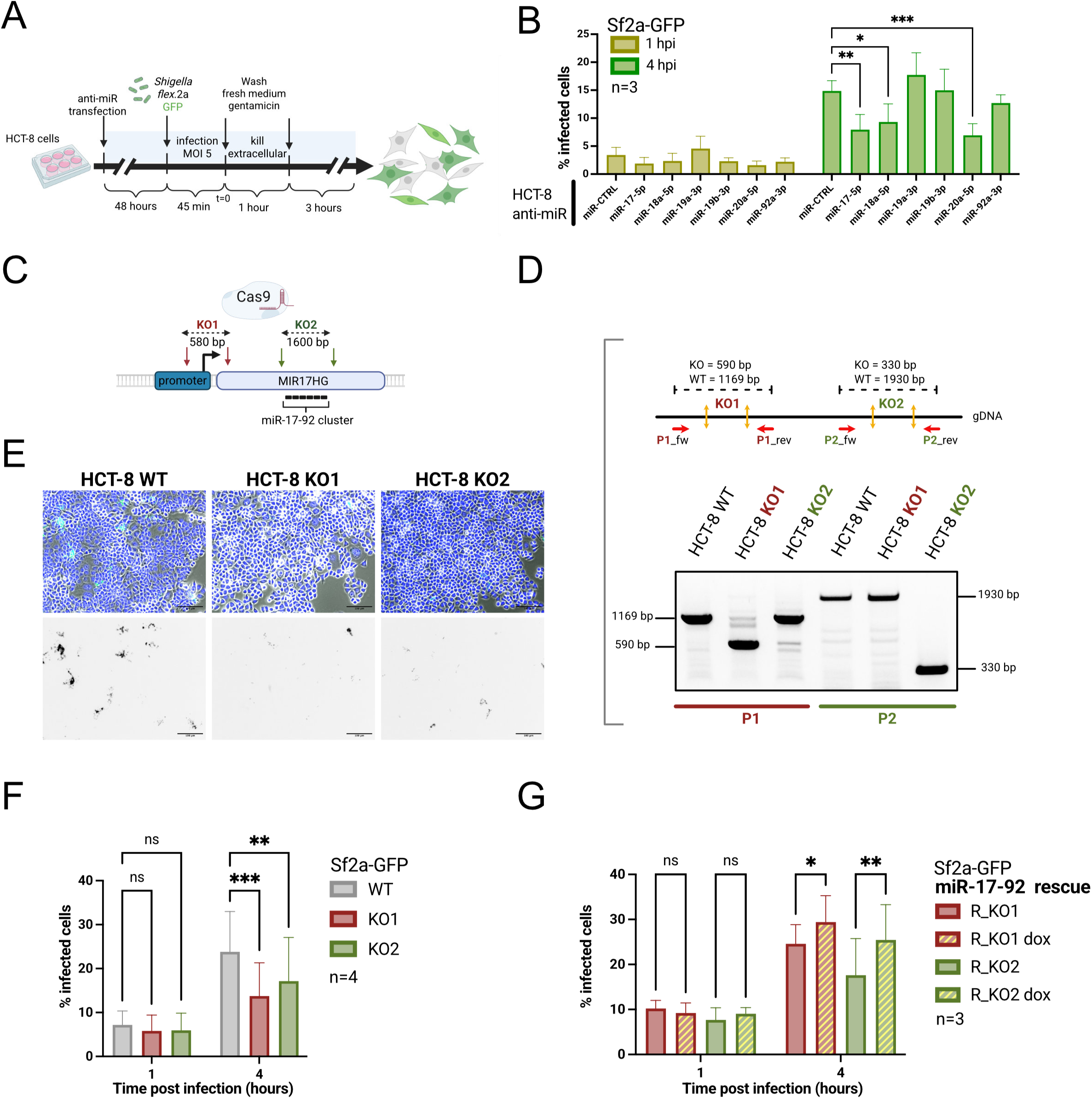
Inactivation of the miR-17∼92 cluster reduces S. flexneri infection of HCT-8 cells. **A** – Experimental setup for anti-miR-mediated inactivation of miR-17∼92 cluster miRNAs followed by Sf2a-GFP infection. HCT-8 cells were transfected with miRNA inhibitors (anti-miR; Table S15) 48 h before infection with Sf2a-GFP. Cells were infected by spinoculation at MOI 5 as described in the Materials and Methods. Time point t = 0 corresponds to the medium exchange for medium containing 100 µg/mL gentamicin to kill extracellular bacteria; after 1 h the medium was exchanged for 10 µg/mL gentamicin and cells were incubated for a further 3 h. **B -** Percentage of Sf2a-GFP-infected cells at 1 and 4 h post-infection (hpi) in HCT-8 cells treated with inhibitors (anti-miR) targeting miR-17∼92 cluster miRNAs, and non-targeting control (miR-CTRL) for 48 h, determined by flow cytometry using the gating strategy shown in Figure S12C. Error bars represent the standard deviation of three replicate experiments. Significance was assessed by repeated-measures two-way ANOVA followed by Šidák’s multiple comparison test (*p < 0.05; **p < 0.01; ***p < 0.001). **C-**CRISPR-Cas9 deletion strategy used to inactivate the miR-17∼92 cluster: KO1 (red), deletion of the promoter region; KO2 (green), deletion of the cluster. **D –** PCR genotyping of the two knockout clones (KO1, red; KO2, green) compared with wild-type HCT-8 cells, analyzed on an agarose gel. The upper panel scheme shows the positions of the primers (Table S15) relative to each deletion and the expected product sizes. **E –** Representative fluorescence microscopy images of HCT-8 WT, KO1 and KO2 cells infected with Sf2a-GFP (green) at MOI 5 for 4 h. Nuclei are stained with DAPI (blue). Lower images, Sf2a-GFP signal in inverted grayscale. Scale bar, 100 µm. **F –** Percentage of infected HCT-8 WT (gray), KO1 (red) and KO2 (green) cells after Sf2a-GFP infection, determined by flow cytometry. Cells were infected in 6-well plates at MOI 5 and collected at 1 and 4 h post-infection, using the gating strategy shown in Figure S12C. Error bars represent the standard deviation of three replicate experiments. Significance was assessed by repeated-measures two-way ANOVA followed by Šidák’s multiple comparison test (**p < 0.01; ***p < 0.001; ns, not significant). **G –** Percentage of Sf2a-GFP-infected cells determined by flow cytometry in knockout cells stably transduced with a doxycycline-inducible construct expressing the miR-17∼92 cluster (Table S15): R_KO1 (red), R_KO1 dox (red with yellow pattern), R_KO2 (green) and R_KO2 dox (green with yellow pattern). Cells were treated for 48 h with 1 µg/mL doxycycline to restore miR-17∼92 cluster expression. After doxycycline washout, cells were infected in 6-well plates at MOI 5 and collected at 1 and 4 h post-infection, using the gating strategy shown in Figure S12C. Error bars represent the standard deviation of three replicate experiments. Significance was assessed by repeated-measures two-way ANOVA followed by Šidák’s multiple comparison test (**p < 0.01; ***p < 0.001; ns, not significant).

We next generated stable loss-of-function lines using two independent CRISPR-Cas9 strategies, removing either the *MIR17HG* promoter (KO1) or the cluster itself (KO2) (Figure 7C, D). Although traces of wild-type bands were still detected by genotyping (Figure 7D), both clones showed a strong depletion of mature miR-17∼92 miRNAs (Figure S13A) and an increased expression of the known cluster targets *BCL2L11* and *PTEN* (47) and of the predicted target *ZNFX1*, as did wild-type cells transfected with a mixture of inhibitors against all cluster miRNAs (Figure S13B).

Infection at MOI 5 revealed a pronounced reduction of the number of infected cells in both knockout lines at 4 h by microscopy (Figure 7E) and by flow cytometry, from 23% in wild-type cells to 13% in KO1 and 17% in KO2, with no significant difference at 1 h (Figure 7F) and no significant variation in cell number (Figure S14A). Two deletions removing different genomic regions therefore converge on the same phenotype, which argues against a contribution of off-target events.

To establish that this phenotype is attributable to the loss of the cluster rather than to clonal variation, we re-expressed miR-17∼92 in both knockout lines from a doxycycline-inducible construct. Induction restored mature miRNA accumulation (Figure S13C) and increased the proportion of invaded cells at 4 h, from 17% to 25% in KO2 and from 24% to 29% in KO1, with no difference at 1 h (Figure 7G). The higher baseline of the uninduced lines is consistent with a leaky expression from the inducible promoter. To examine bacterial entry directly, we measured early bacterial association by stopping the infection after the 30 min incubation step, before the addition of gentamicin. The proportion of GFP-positive cells was indistinguishable between the three lines (Figure S14B), indicating that the loss of the cluster does not affect early association and invasion.

We then asked whether this requirement extends beyond HCT-8 cells. In HCT116 cells (Figure S14C, S14D), a deletion of the *MIR17HG* promoter reproduced the phenotype, the proportion of invaded cells falling from approximately 20% in the control clone to 8% at 4 h (Figure S14E), without variation in cell number between infected and non-infected samples (Figure S14F).

Overall, these results show that reducing miR-17∼92 activity, acutely with inhibitors or constitutively by deletion, lowers the susceptibility of epithelial cells to *S. flexneri*, and that restoring the expression of the cluster reverses this effect. This is the converse of the phenotype obtained by transcriptional activation of *MIR17HG*, and in HCT-8 cells it arises after the earliest phase of infection, since early bacterial association and invasion are unaffected in the knockout lines.

### miR-17∼92 supports the intracellular survival and replication of S. flexneri but not of Salmonella

The flow cytometry and microscopy data report the proportion of cells containing bacteria, which could fall either because fewer bacteria survive within each cell or because fewer infected cells persist, or both. To distinguish these possibilities, we quantified the intracellular bacterial load, the replication rate and the cell-to-cell spread in the knockout lines.

Gentamicin protection assays showed comparable intracellular bacterial counts at 1 h but an approximately 60-fold reduction in both knockout lines at 4 h (Figure 8A). Over the same period the proportion of infected cells falls only about 2-fold, from 28.3% to 13.7% and 17.1%, so that the bacterial load per infected cell is reduced some 30-fold. Infection with the Sf2a-TIMER strain reproduced the reduction of invaded cells at 4 h (Figure S14G) and gave a lower green:red ratio than in wild-type cells (Figure 8B), indicating that the bacteria present in the knockout cells replicate more slowly. Plaque assays showed no difference in plaque area (Figure 8C), indicating that cell-to-cell spread is not affected. We further confirmed that the phenotype does not depend on bacterial spread by comparing the wild-type strain *Shigella flexneri* 5a M90T (Sf5a-GFP) with an isogenic Δ*icsA* mutant (Sf5a-Δ*icsA*-GFP), which is defective in actin-based motility and therefore in intra- and intercellular spread. With both strains the proportion of infected cells was reduced in the knockout lines, by microscopy (Figure S15A–C) and by flow cytometry (Figure S15D, E and F), the Δ*icsA* mutant giving the same reduction without an increase over time, consistent with its inability to spread. Thus, the effect of miR-17∼92 disruption does not require bacterial dissemination and is apparent in initially invaded cells.

**Figure 8:**
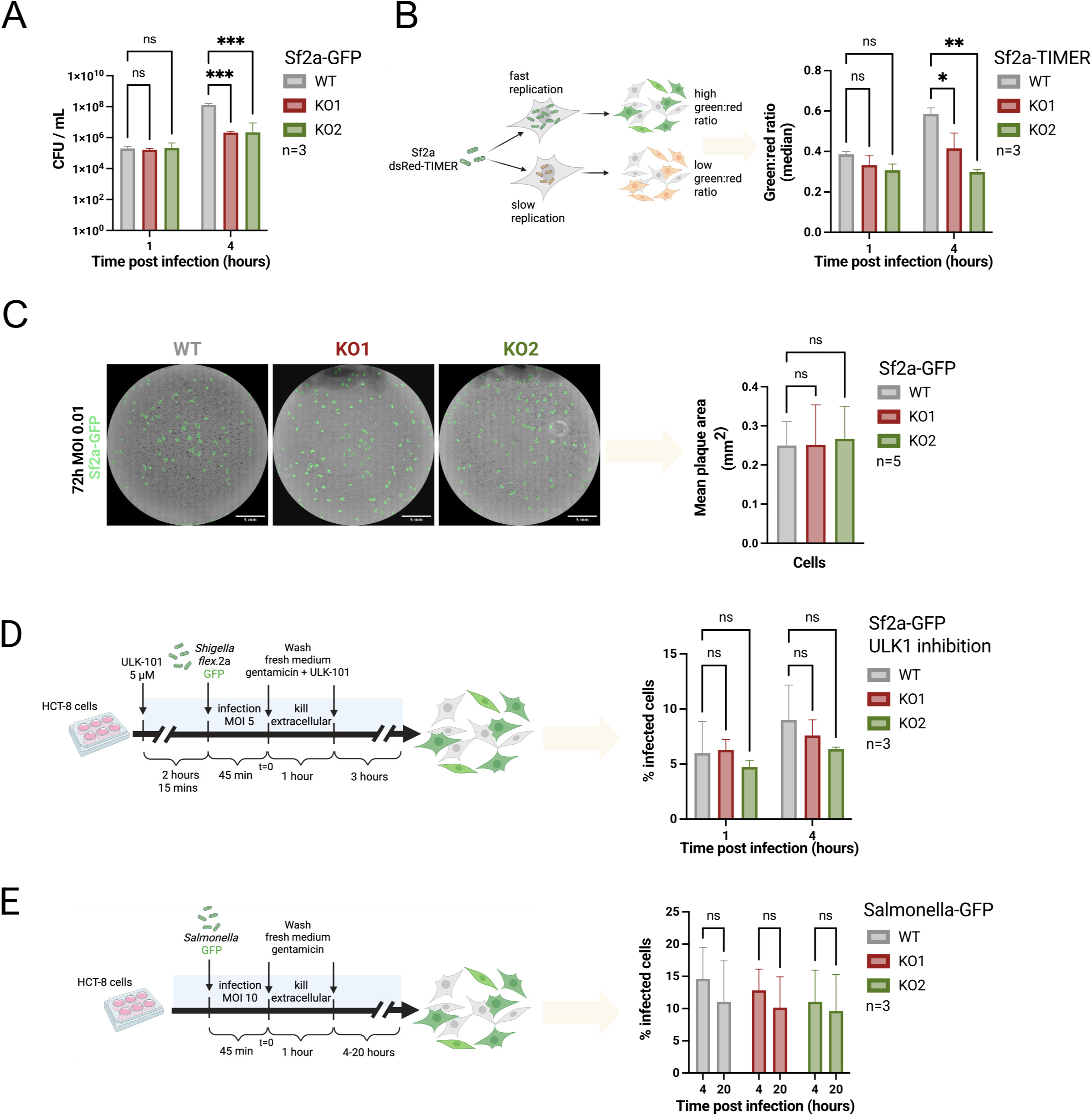
Deletion of the miR-17∼92 cluster reduces intracellular bacterial levels. **A** – Gentamicin protection assay on HCT-8 WT (gray) and miR-17∼92 knockout KO1 (red) and KO2 (green) cells infected with Sf2a-GFP at MOI 5 for 1 and 4 h. CFU/mL are shown for three independent replicate experiments. Error bars represent the standard deviation. Significance was assessed by repeated-measures two-way ANOVA followed by Šidák’s multiple comparison test (***p < 0.001; ns, not significant). **B –** Left panel, schematic representation of changes in green:red fluorescence ratio reflecting dsRed-TIMER maturation. Fast replicating bacteria accumulate un-matured dsRed-TIMER (higher green:red ratio) while slow replicating bacteria accumulate matured dsRed-TIMER (lower green:red ratio). Right panel, Green:red ratio in HCT-8 WT (gray), KO1 (red) and KO2 (green) cells infected with Sf2a-TIMER at MOI 5 for 1 and 4 h. The dsRed-TIMER green:red fluorescence intensity ratio (FITC:PE-CF594) was calculated for each cell, and the y-axis shows the median of the ratios across the population. Error bars represent the standard deviation of three biological replicates. Significance was assessed by repeated-measures two-way ANOVA followed by Šidák’s multiple comparison test (*p < 0.05; **p < 0.01; ns, not significant). **C** – Left panel, representative whole-well images from a plaque assay on HCT-8 WT, KO1 and KO2 cells infected with Sf2a-GFP at MOI 0.001 for 72 h. Images were acquired by fluorescence microscopy and stitched to reconstitute the whole well. Scale bar, 5 mm. Right panel, quantification of five biological replicate experiments, each performed in three technical replicates, showing the mean plaque area (mm²). Error bars represent the standard deviation of the five biological replicates. **D –** Left panel, experimental workflow for HCT-8 WT, KO1 and KO2 infection with Sf2a-GFP in condition of autophagy inhibition using the ULK1 inhibitor ULK-101 at 5µM (64) as described in the Materials and Methods. Right panel, percentage of infected cells at MOI 5, 1 h and 4 h post-infection, determined by flow cytometry using the gating strategy shown in Figure S12C. Error bars represent the standard deviation of three replicate experiments. Significance was assessed by two-way ANOVA followed by Šidák’s multiple comparison test (ns, not significant). **E** – Left panel, experimental workflow for HCT-8 WT, KO1 and KO2 infection with *Salmonella*-GFP as described in the Material and Methods. Right panel, percentage of Salmonella-GFP-infected cells at MOI 10, 4 h and 20 h post-infection, determined by flow cytometry using the gating strategy shown in Figure S12C. Error bars represent the standard deviation of three replicate experiments. Significance was assessed by repeated-measures two-way ANOVA followed by Šidák’s multiple comparison test (ns, not significant).

Autophagy is one of the major cell-autonomous defense mechanisms against cytosolic bacteria (16). Since *ULK1* and *ATG16L1*, two central components of this pathway, are respectively up-regulated and stabilized in invaded cells (Figure S15G, Table S5), we treated wild-type, KO1 and KO2 cells with ULK-101 (5 µM), an inhibitor of the ULK1 kinase upstream of ATG16L1 (64), before and after infection (Figure 8D). In the presence of the inhibitor the proportion of infected cells in the knockout lines rose towards the wild-type level and the difference between the three lines was no longer significant, although a residual reduction remained apparent; cell number was unchanged (Figure S15H). De-repression of ULK1 in the knockout cells may therefore contribute to the reduced intracellular survival of *S. flexneri*. The loss of a significant difference under inhibition does not, however, demonstrate that the three lines behave identically.

We then asked whether this requirement is specific to *S. flexneri* or extends to another invasive enteropathogen. Wild-type, KO1 and KO2 cells were infected with GFP-expressing *Salmonella enterica* serovar Typhimurium at MOI 10 in the presence of gentamicin, and analyzed at 4 and 20 h, conditions adapted to the replication kinetics of this pathogen (65). The proportion of infected cells was indistinguishable between the three lines by flow cytometry (Figure 8E) and by microscopy (Figure S16A), and the GFP fluorescence intensity was likewise unchanged at both time points, indicating that the intracellular replication of *Salmonella* is not affected (Figure S16B). Finally, we asked whether miR-17∼92 also affects the infection by an unrelated viral pathogen, known to be restricted by autophagy (66). Cells infected with GFP-expressing Sindbis virus (SINV-GFP) and followed over 48 h showed a reduced GFP fluorescence in both knockout lines (Figure S17A and B), indicating that the requirement may extend beyond bacterial pathogens. Over this longer time frame, however, a contribution of the proliferative and survival functions of the cluster to the viral output cannot be excluded.

Overall, these results show that the loss of miR-17∼92 restricts *S. flexneri* after uptake, as fewer bacteria are recovered per infected cell, while bacterial entry and cell-to-cell spread are unaffected. The TIMER data indicate slower replication, although a contribution of reduced bacterial survival cannot be excluded. Inhibition of ULK1 raised infection in the knockout lines to a level no longer significantly different from wild type, which is consistent with a contribution of this pathway and does not exclude additional mechanisms. This restriction is not shared by *Salmonella*, whose intracellular replication is unchanged in the same cells.

## DISCUSSION

The host response to bacterial infection is dominated by the transcriptional cell innate immunity program triggered by pathogen recognition, which is engaged in invaded as well as in bystander cells and masks the regulation which follows internalization. In the present work, we addressed this limitation with two omics approaches applied to the same infection model. Orthogonal organic phase separation reports protein–RNA association irrespective of polyadenylation and therefore gives a broad view of the RNA-bound proteome of infected cells.The metabolic labeling of nascent RNA in invaded cells sorted from bystanders separates transcription from decay and removes the paracrine contribution which is otherwise included in measurements made on whole infected monolayers. Used together, these two approaches resolved the post-transcriptional component of the host response at an amplitude which steady-state transcriptomics of bulk populations does not reach. In this work we reveal that *S. flexneri* invasion reduces the RNA-bound proteome, stabilizes pre-existing transcripts enriched in miR-17∼92 targets and lowers the activity of a cluster whose host gene is repressed at the transcriptional level. Functional work on miRNAs in bacterial infection has so far proceeded one miRNA at a time, through microscopy based functional screens of individual mimics or inhibitors which identified single miRNAs, or members of one seed family, as restriction or susceptibility factors for *Salmonella* (40) and for *S. flexneri* (42–44). Reading the response at the level of the transcriptome pointed instead to a polycistronic cluster, which we then tested functionally as a unit. To our knowledge, the silencing of miR-17∼92 activity in invaded cells has not been described as a host response to *S. flexneri* infection so far.

Our proteomic data show that invasion reduces the association of a large part of the host proteome with RNA, with 910 proteins depleted from the RNA-bound fraction against 15 enriched. Since only 3.5% of the RNA-bound proteins are also reduced in the total proteome, changes are most likely due to differential association with RNA rather than to their abundance. This comparison is made at equal protein input and therefore describes the composition of the RNA-bound fraction; a quantitative measurement of the yield of the fraction itself, or a spike-in normalization, would be needed to convert it into an absolute loss. Interestingly, consistent with previous findings (32), we did not detect any S. flexneri protein significantly enriched in the RNA-bound fraction of infected cells. However, the strong excess of host over bacterial proteins in these extracts means that low-abundance secreted effectors may have remained below the detection limit, despite the detection of 185 S. flexneri proteins in the input fraction. Thus, although our data provide no evidence for direct binding of bacterial effectors to RNA, indirect effects of secreted effectors on host RNA-binding proteins cannot be ruled out.

This loss of contacts could also reflect a redistribution of transcripts into ribonucleoprotein condensates, a possibility that is relevant here since *S. flexneri* infection has been shown to affect stress granule formation (67, 68). The OspC family effectors ADP-riboxanate the eIF3 complex and arrest translation (67); such an arrest would by itself remove the initiation factors from transcripts and lower the number of crosslinkable contacts. In line with this, EIF3C is depleted from the RNA-bound fraction of infected cells, the other eIF3 subunits moving in the same direction without reaching our thresholds. An effector-driven arrest of translation is therefore a likely contributor to the depletion we observe.

The innate immunity-driven transcriptional program is shaped by the destabilization of AU-rich element-containing transcripts, by the sequestration of mRNAs into stress granules, by the chemical modification of transcripts and by miRNA-mediated repression (3, 69). The changes in RNA turnover that we observed are dominated by the accumulation of pre-existing transcripts, which points to a loss of specific destabilizing activity rather than the general loss of a decay pathway. The stabilized transcripts are enriched in miR-17∼92 targets, by curated as well as by predicted annotation. Independently of both, the transcripts carrying the corresponding seed matches show a transcriptome-wide shift of the old:new ratio, with a magnitude that follows the hierarchy of site types (7mer-A1, 7mer-m8, 8mer). This enrichment for seed families of a single cluster argues against a general element-based mechanism such as the relief of AU-rich element-mediated decay, which would not discriminate between seeds. The targets of the cluster nevertheless account for only part of the stabilized set, 315 of the 1,204 transcripts, so that other routes are likely to contribute. The decay machineries are themselves affected in the RNA-bound proteome of infected cells, which is depleted of factors from each of the major decay routes: the 51-31 pathway (XRN1, EDC3), the exosome and its cofactors (EXOSC2, GTPBP1, ZCCHC8), uridylation-dependent 31-51 decay (DIS3L2), and nonsense-mediated decay (UPF2, SMG6). Our SLAM-seq measurement is a snapshot taken at one labeling window rather than a kinetic model, and transcripts synthesized after invasion but before the 4sU pulse are read as pre-existing, so that part of the apparent accumulation could reflect the timing of transcription rather than a change in decay. Transcription inhibition with triptolide does not share this limitation, and reproduced the direction of the metabolic labeling classification for eight transcripts tested, the stabilized and destabilized sets separating completely. The amplitude it measures is necessarily underestimated, invaded cells being a minority in the bulk infected populations used for this assay. The stabilization is therefore supported by an independent approach.

MIR17HG is transcriptionally repressed in invaded cells, yet mature miRNA levels remain unchanged relative to bystander cells despite a reduction in their activity. This is consistent with the long half-lives of mature miRNAs, many of which exceed 24 h (46), resulting in a slow turnover relative to the four-hour duration of our experiment. Thus, MIR17HG repression is unlikely to account for the acute loss of miRNA activity but may limit the replenishment of the mature miRNA pool over longer timescales. Although *S. flexneri* infection can trigger the selective degradation of individual mature miRNAs, as reported for PNPT1-mediated turnover of miR-29b-2-5p (42), the cluster miRNAs show no such decrease in our conditions. The dissociation between unchanged mature miRNA levels and reduced activity points to a defect downstream of miRNA biogenesis, potentially involving RISC loading, Argonaute availability, target accessibility or competition from an excess of target sites, whether carried by host transcripts or bacterial RNA. Small-RNA sequencing measures the total mature miRNA pool rather than the fraction loaded into Argonaute; therefore, unchanged mature miRNA levels do not necessarily imply unchanged functional loading. Moreover, AGO1 and AGO2 can have distinct, context-dependent contributions to miRNA-mediated regulation (70). Interestingly, the RNA-bound proteome of infected cells is depleted of several miRNA pathway components, including AGO1, TARBP2, DGCR8, UBR5 (71) and EIF4ENIF1 (72), despite unchanged total protein abundance. The reduced RNA association of AGO1 and TARBP2 is consistent with altered RISC loading or engagement with target RNAs, while that of UBR5 and EIF4ENIF1 may reflect impaired downstream effector activity. Both changes could contribute to the stabilization of miRNA target transcripts. Our citrine reporter carries a perfect match in its 31 UTR and is therefore subject both to AGO2-mediated cleavage and to AGO1 seed-dependent repression; the loss of activity we observe thus reflects both modes of regulation, and is consistent with the stabilization of endogenous transcripts carrying miR-17∼92 seed matches in proportion to site strength.

Perturbing the cluster in either direction changes the outcome of infection, showing that its activity supports *S. flexneri*. Activating it increases both the proportion of infected cells and the bacterial load, while inhibiting or deleting it reduces infection at post-entry steps and limits intracellular replication. Of the individual arms, only miR-17/20a and miR-18a score, but we do not take the null results for miR-19a-3p, miR-19b-3p and miR-92a-3p as evidence that these arms are dispensable. Each one is buffered by a redundant seed: miR-19a-3p and miR-19b-3p by each other, and miR-92a-3p by miR-25-3p of the miR-106b-25 cluster, which is expressed here and unaffected by infection (Figure S10F, I). Many targets also carry sites for several members at once, so their repression reflects the output of the locus as a whole. The cluster, rather than any single miRNA, is thus the relevant unit. These perturbations do, however, act by changing mature miRNA levels, whereas infection leaves these levels intact and reduces activity, so they identify which arms matter without reproducing the mechanism the host uses.

Each member of the cluster has hundreds of targets, so the effect on infection is unlikely to run through a single effector and is more probably distributed across several arms of cell-autonomous immunity. Autophagy is nonetheless the most direct convergence, and the miR-17/20a seed acts at two successive steps of it: ULK1, which initiates autophagy, is a validated target of this seed (73), as is ATG16L1 downstream of it (74). Both genes behave as expected in invaded cells: ULK1 and ATG16L1 are up-regulated, ATG16L1 through stabilization of its pre-existing fraction, which is the signature of lost miRNA-mediated decay. ULK1 also lies among the leading-edge genes (GSEA analysis) of the mTOR and phosphoinositide signatures separating invaded from bystander cells, consistent with its position downstream of mTORC1. Finally, ULK1 inhibition attenuates the difference in infection between wild-type and cluster-deleted cells, although a residual trend remains. Together, these findings identify autophagy as one contributor to the infection phenotype, within the broader impact of miR-17∼92 on multiple host targets.

The two perturbations of miR-17∼92 cluster (activation and knockout) produce asymmetric phenotypes. The proportion of infected cells changes by at most 2-fold in either direction, whereas the intracellular bacterial load doubles upon cluster activation but falls approximately 60-fold upon deletion. This corresponds to only a 1.4-fold increase in bacterial load per infected cell upon activation, compared with a 30-fold decrease upon deletion. The main difference therefore lies in the intracellular control of the bacteria rather than in the establishment of infection.

*S. flexneri* already antagonizes autophagy through its secreted effectors (21, 75, 76), leaving little residual autophagic restriction for further activation to relieve, which could explain the modest effect of activation on bacterial load. A 1.4-fold increase per infected cell may also fall below the resolution of the TIMER assay, accounting for the unchanged replication rate, whereas the much larger reduction in the knockout cells is readily detected.

The requirement for the cluster does not reflect a general antibacterial function, as Salmonella replication is unaltered in the same cells. Comparative screening has likewise identified largely non-overlapping sets of miRNAs controlling *Salmonella* and *S. flexneri* in epithelial cells (43). Both pathogens deploy effectors that antagonize autophagy, SopF in *Salmonella* (77) IcsB and VirA in *S. flexneri*. The selectivity we observe is more readily attributed to their distinct intracellular lifestyles, cytosolic for *S. flexneri* and largely vacuolar for *Salmonella*, than to a difference in autophagy evasion *per se*. We observed that in HCT-8 cells, deletion of the miR-17∼92 cluster also led to a decrease in GFP signal during infection with SINV-GFP. This is consistent with previous reports that autophagy can restrict Sindbis virus infection (66). Together, these observations suggest that miR-17∼92 limits an autophagy-dependent defense that can act against cytosol-accessible pathogens, while having little impact on predominantly vacuolar Salmonella.

Finally, the transcriptional repression of MIR17HG may be collateral to the growth arrest that accompanies invasion, this being a proliferation-associated locus. The loss of cluster activity is nonetheless mechanistically distinct, occurring while mature miRNA levels remain unchanged, and we interpret it as a response of the invaded cell to cytosolic bacteria, withdrawing an activity upon which the pathogen depends.

## MATERIALS AND METHODS

### Mammalian cell lines and cell culture

HCT-8 cells (ATCC CCL-244), HCT-116 (ATCC CCL-247) cells together with derived stable cell lines and knockouts, and 293T cells (ATCC CRL-3216) were grown in DMEM (61965, Gibco) supplemented with 10% fetal bovine serum (FB 1090/500, BioSera) and 1% penicillin-streptomycin (Gibco). All cells were maintained at 37 °C in a 5% CO₂ humidified atmosphere. Where required, the culture medium was supplemented with 2 µg/mL puromycin (UP9200-A, Euromedex), 10 µg/mL blasticidin (30-100-RB, Corning) or 1 µg/mL doxycycline (D9891, Sigma-Aldrich).

### Transfection and transduction

HCT-8 cells were transiently transfected with plasmids (Table S15) using Lipofectamine 3000 (Thermo Fisher Scientific) according to the manufacturer’s protocol. Transfections of miRNA inhibitors (IDT; Table S15) were performed using Lipofectamine RNAiMAX (Thermo Fisher Scientific) at a final concentration of 30 nM, according to the manufacturer’s protocol. Infections were carried out 24 h (reporter plasmids) or 48 h (miRNA inhibitors) post-transfection.

Lentiviral particles were produced by transfecting 293T cells in 6-well plates with 1.5 µg of vector (Table S15) and 1.5 µg of the packaging plasmids psPAX2 and pVSV-G (4:1 ratio). Viral supernatant was collected after 48 h and filtered through a 0.45 µm PES filter. Cells were transduced in 6-well plates using 500 µL of supernatant and 500 µL of fresh medium supplemented with 10 µg/mL polybrene (T13720, TargetMol). The medium was changed after 24 h, and selection with the appropriate antibiotic was started after 48 h. Cells were maintained under selection for a minimum of 10 days before experiments.

### Bacterial strains and bacterial culture

The *Shigella flexneri* 2a strain used in this study expresses GFP from the pFPV25.1 plasmid (Addgene #20668; (78) and is referred to as Sf2a-GFP. Wild-type *S. flexneri* 2a was also transformed with pNG141, expressing dsRed-TIMER (Sf2a-TIMER), or with pBR09, expressing BFP (Sf2a-BFP). Both plasmids are listed in Table S15 and derive from the kanamycin-resistant, pSC101-based pBR08 backbone (79). GFP-expressing *S. flexneri* 5a M90T (Sf5a-GFP), *S. flexneri* 5a Δ*icsA* (M90T, Δ*icsA*::Ω-SpR; (80) and *Salmonella enterica* serovar Typhimurium (NCTC 12023) were obtained by transforming each strain with the pBR08 plasmid expressing GFPmut3.

*Shigella* was grown on tryptic soy broth (TSB) agar containing 0.01% Congo red and either 100 µg/mL carbenicillin (Sf2a-GFP) or 50 µg/mL kanamycin (Sf2a-TIMER, Sf2a-BFP, Sf5a-GFP, Sf5a Δ*icsA*-GFP), to select individual red colonies retaining the virulence plasmid. GFP-expressing *Salmonella* was grown on LB agar plates containing 50 µg/mL kanamycin. Individual colonies were cultured overnight at 37 °C with shaking in LB medium supplemented with the corresponding antibiotic. Before infection, bacteria were diluted 1:50 in fresh LB medium without antibiotics and grown at 37 °C to OD₆₀₀ 0.3 (*Shigella*) or OD₆₀₀ 2 (*Salmonella*).

### Bacterial infections of mammalian cells

HCT-8 cells were seeded in 6-well or 12-well plates 2 days before infection to reach approximately 80–90% confluence.

*Shigella* infections were performed at a multiplicity of infection (MOI) of 5, 10 or 40. Bacteria were grown to OD₆₀₀ 0.3 (1.5 × 10⁸ bacteria/mL), collected by centrifugation at 3,500 g for 10 min, washed in PBS and resuspended in complete DMEM without penicillin-streptomycin. Infection was performed by spinoculation at 900 g for 10 min at room temperature, followed by incubation for 30 min at 37 °C in a 5% CO₂ humidified incubator. Cells were washed three times with PBS, the medium was replaced with fresh medium containing 100 µg/mL gentamicin (Gibco), and cells were incubated for 1 h at 37 °C to kill extracellular bacteria; this corresponds to t = 1 h of infection unless specified otherwise. The medium was then exchanged for fresh medium containing 10 µg/mL gentamicin and cells were incubated for a further 3 h (t = 4 h) or 5 h (t = 6 h) at 37 °C until analysis. Cell counting was performed using a LUNA^TM^ automated cell counter devise.

The infection in ULK1 inhibition condition was performed as described above, with cells pre-treated for 2h15 min with ULK-101 inhibitor of autophagy (Sigma Aldrich SML3480) at 5µM final concentration (64) and the inhibitor was maintained throughout the experiment.

*Salmonella* infections were performed at MOI 10 for 4 h and 20 h, following a similar procedure. Gentamycin was maintained during the full 20h. Bacteria were collected at OD₆₀₀ 2 (1.6 × 10⁹ bacteria/mL), spinoculation was performed at 250 g for 10 min, and cells were incubated for 20 min at 37 °C.

### Orthogonal organic phase separation

The OOPS protocol was adapted from (52, 81). Each infected (INF) and non-infected (non-INF) experiment was performed in 6-well plates containing approximately 9 × 10⁶ HCT-8 cells in total. Infection was performed with Sf2a-GFP at MOI 200 as described above, with minor modifications: 50 µg/mL gentamicin was maintained throughout the experiment, and t = 0 was defined after an initial 30 min killing of extracellular bacteria. A non-infected mock sample was processed in parallel. After 4 h, cells were washed three times with PBS and UV-crosslinked at 254 nm (400 mJ/cm²) on a Vari-X-link device. Cells were then lysed in 500 µL of 1× RIPA buffer without SDS (20-188, Merck) containing protease inhibitors (A32953, Thermo Fisher Scientific) and 50 U of RNasin ribonuclease inhibitor (Promega). Cells were scraped, pooled and incubated on ice for 15 min. The extract was centrifuged at 12,000 g for 10 min at 4 °C to pellet intact bacteria and debris, and the cytosolic supernatant was mixed with 3 volumes of TRI Reagent LS (MRC). Input (non-crosslinked) samples were processed identically but without the crosslinking step, and input proteins were precipitated with methanol from the organic phase. The pellet fraction obtained after the 12,000 g centrifugation of the same non-crosslinked sample was resuspended in RIPA buffer, sonicated and mixed with 3 volumes of TRI Reagent LS; pellet proteins were then precipitated with methanol from the organic phase. These fractions were analyzed by western blot as a lysis control, to verify that bacterial proteins remained in the pellet. Crosslinked samples were further processed to enrich for RNA-binding proteins (RBPs) by three successive isolations of the interphase, which contains proteins associated with nucleic acids. Interphase separation was performed with TRI Reagent LS (first isolation) and TRI Reagent (second and third isolations), following the chloroform extraction steps of the RNA extraction protocol. Interphase proteins were precipitated with 9 volumes of methanol and pelleted by centrifugation at 14,000 g for 10 min at room temperature. Free proteins were precipitated with methanol from the organic phase of the first interphase separation of crosslinked samples. RBP-enriched samples were resuspended in 100 µL of 100 mM TEAB (T7408, Sigma-Aldrich) containing 1% SDS, treated with RNase A/T1 (EN0551, Thermo Fisher Scientific), and the proteins were purified from the organic phase with TRI Reagent as described in Villanueva et al. (2020). All precipitated protein samples were resuspended in 100 mM TEAB, 1% SDS, quantified using the Pierce BCA Protein Assay (Thermo Fisher Scientific) and analyzed by western blot (antibodies listed in Table S15) or mass spectrometry. Three replicate experiments were analyzed.

### Mass spectrometry and data analysis

Protein abundances were quantified as log_2_-transformed intensities for two fractions, total cytosolic lysate (INPUT) and the RNA-bound protein-enriched fraction obtained by OOPS, each with three biological replicates of non-infected (non-INF) and infected (INF) cells.

For both mass spectrometry experiments, 10 µg of proteins were precipitated by adding five volumes of ice-cold methanol, 0.1 M ammonium acetate, washed twice with 0.1 M ammonium acetate in 80% methanol and lightly dried under vacuum (Speed-Vac concentrator). Proteins pellets were resuspended in 50 mM ammonium bicarbonate and submitted to reduction (5 mM DTT), alkylation (10 mM iodoacetamide), and digested with 300 ng of trypsin overnight. Generated peptides were analyzed by nano-scale liquid chromatography–mass spectrometry (nanoLC-MS/MS) on a nanoElute 2 coupled to a TIMS-TOF Pro 2 mass spectrometer (Bruker Daltonik GmbH) using a data-independent acquisition and parallel accumulation serial fragmentation (PASEF). Peptides were separated on an IonOpticks Aurora Elite column (25 cm by 75 μM, 1.7-μm particle size, and 120-Å pore size; AUR3-15075C18-CSI) with 45-min gradients. Raw DIA data were searched against a pooled library containing Uniprot’s *Shigella flexneri 2a* and Swissprot Human (v.2024_04, 4 103 and 20 436 sequences respectively) and common contaminants (115 sequences) using DIA-NN 1.9. DIA-NN normalization and MBR were used and carbamidomethylation (C) was considered as a fixed modification. Data are available via ProteomeXchange with identifier XXXXXXXX. Prostar 1.36.1 was used for the initial statistical analyses of the intensities, detected/identified proteins from spectrum were flagged as “D”; Missing values were imputed with det quantile 1% and flagged as “P” (partially observed value), and “M” (missing in the entire condition). Data were further analyzed by applying following filtering criteria: a protein was considered quantified in a condition when at least two replicates carried a “D” status (detected/identified from spectrum); “P” replicates kept their value and “M” replicates were set to missing. Proteins failing this criterion in both conditions were excluded. Proteins meeting it in one condition only were retained and flagged as presence/absence events; all replicates of the condition that failed the criterion were replaced by the minimum value of the corresponding column before model fitting. For these proteins the fold change is relative to the detection floor and the moderated t statistic is anti-conservative; they are flagged accordingly in Tables S1 and S2. Pairwise differential abundance was assessed using the limma moderated t-test with empirical Bayes variance shrinkage (eBayes, intensity trend), across two comparisons: INPUT or OOPS infected versus non-infected. P-values were adjusted by the Benjamini–Hochberg procedure; proteins were considered significantly regulated at FDR < 0.05 and |log_2_FC| ≥ 1, corresponding to a twofold difference in abundance. All detected proteins were grouped by k-means clustering and visualized as abundance heatmaps. Clustering was performed independently within each detection-pattern group (detected in both protocols, in INPUT only, or in OOPS only), with a total budget of k = 6 allocated to groups in proportion to their size; the final number of clusters is the sum of the per-group allocations. For clustering only, missing values were replaced by the row mean. Proteins were classified into three mutually exclusive categories based on reviewed UniProt annotations (Swiss-Prot): RNA-binding proteins (GO:0003723), glycoproteins (CARBOHYD feature) and all remaining proteins (Other); source organism (*Shigella flexneri* or Homo sapiens) was annotated separately. Per-protein mean log₁₀ abundances were Z-score normalized across all detected proteins within each fraction. Category-level enrichment was assessed by comparing Z-score distributions against the Other background using a two-sided Wilcoxon rank-sum test, with effect size reported as the difference in median Z-score (ΔmZS). Gene set enrichment analysis was performed with fgsea (82), ranking proteins by Z-score, against the MSigDB (v2026.1) Gene Ontology Molecular Function collection. Analyses and graphical representations were performed in R (version 4.5) using limma, ComplexHeatmap, fgsea, ggdist and ggplot2.

### Metabolic labeling of S. flexneri infected HCT-8 cells and FACS sorting

HCT-8 cells were grown in 6-well plates and infected with Sf2a-GFP at MOI 40 as described above, with minor modifications. After spinoculation and PBS washes, cells were treated with 50 µg/mL gentamicin for 30 min at 37 °C in a 5% CO₂ humidified incubator. The medium was then replaced with DMEM supplemented with 10% FBS, without penicillin-streptomycin, containing 100 µM 4-thiouridine (T384010, Toronto Research Chemicals) and 10 µg/mL gentamicin (Gibco); this corresponds to time point t = 0. Cells were incubated at 37 °C for 4 h, washed and detached with 500 µL of 0.05% trypsin-EDTA (Gibco) for 10 min. Mock non-infected control cells were processed in parallel. All cell pelleting steps were performed at 900 g for 5 min.

Cells were washed with PBS and fixed with glyoxal as described by (83). Briefly, the PBS-washed cell pellet was resuspended in 500 µL of freshly prepared 3% glyoxal working solution (2.8 mL water, 0.79 mL 100% ethanol, 0.31 mL 40% glyoxal (50649, Sigma-Aldrich), 30 µL acetic acid, adjusted to pH 4–5 with a few drops of 1 M NaOH) and incubated on ice for 15 min. Fixed cells were washed with PBS and stored in RNAlater (Sigma-Aldrich) at 4 °C until sorting.

Before sorting, the cell pellet was resuspended in 300 µL of PBS supplemented with 15 µL (150 U) of RNase inhibitor (RNasin, Promega) and 10 µL of 1 M dithiothreitol (Sigma-Aldrich). Cells were sorted on a BD FACSMelody to collect pure populations of GFP-positive (invaded) and GFP-negative (bystander) cells.

### RNA extraction and sample preparation for SLAM-seq

Labeled RNA was extracted from sorted cell pellets using 1 mL of TRI Reagent (MRC) according to the manufacturer’s protocol. The RNA quality of each sample was assessed on a 2100 Bioanalyzer system (Agilent Technologies) using an RNA 6000 Nano kit. RNA labeling was assessed by biotinylating the incorporated 4sU using MTSEA biotin-XX (BTM90066, Ozyme), as described by (84) and adapted for dot blot detection of 4sU incorporation. Briefly, the reaction (5 µg RNA, 10 mM HEPES pH 7.5, 1 mM EDTA, 5 µg MTSEA biotin-XX freshly dissolved in DMSO, in a total volume of 250 µL) was carried out for 30 min at room temperature in the dark. RNA was recovered by phenol/chloroform extraction followed by ethanol precipitation and resuspended in water. 250 ng of RNA was applied to a nylon membrane (Hybond-N+, Cytiva) and crosslinked twice using the autocrosslink setting at 254 nm (Stratalinker, Stratagene). Biotinylated RNA was revealed by chemiluminescence using streptavidin-HRP.

Labeled total RNA was alkylated using iodoacetamide (IAA) as described previously (53, 85). Briefly, 1 µg of total RNA was incubated for 15 min at 50 °C in a total volume of 50 µL (50% DMSO, 10 mM IAA, 50 mM sodium phosphate pH 8). The reaction was stopped by adding 1 µL of 1 M DTT. RNA was precipitated overnight at −80 °C by adding 171 µL ethanol, 5 µL of 3 M sodium acetate and 1 µL of glycogen. RNA was pelleted by centrifugation (12,000 g, 30 min, 4 °C) and resuspended in 12 µL of water. RNA quality was assessed again on the 2100 Bioanalyzer system, and samples with an RNA integrity number (RIN) between 7.8 and 10 were used for sequencing library preparation.

Library preparation and sequencing were performed by BGI Tech Solutions (Hong Kong). Briefly, a stranded sequencing library was prepared from alkylated total RNA after rRNA depletion, and paired-end 100 bp sequencing was performed on the DNBSEQ platform, generating approximately 100 M clean reads per sample. A small RNA library was prepared from the small RNA fraction of the same total RNA samples, taken before alkylation, using a unique molecular identifier (UMI) protocol, and sequenced as 50 bp single-end reads on the same platform, generating approximately 20 M clean reads per sample. Raw sequencing data have been deposited in the GEO repository under accession number XXXXXXX and XXXXXXX.

### SLAM-seq data analysis

After initial quality control using FastQC, sequencing reads were cleaned from residual rRNA contamination using Riboselector tool (Deng ZL, et al. 2022). Reads were then mapped on human reference genome GRCh38 using HISAT-3N (Zhang Y. et al. 2021) which accounts for s^⁴^U-induced T-to-C substitutions during alignment. The gene coverage conformity and potential 5’ or 3’ bias of the aligned reads were verified using geneBody_coverage tool (RSeQC,(86)) over 3802 housekeeping genes. The mismatch profile of all aligned reads was verified using mismatch_profile tool (RseQC) to detect T-to-C or A-to-G overrepresentation corresponding to the 4sU conversion signals. Normalized bigwig coverage files, used for visualizations, were computed using samtools (87) and deepTools 2 (88) allowing to distinguishing old (no conversion) and new (at least one conversion) reads. Per-gene new-to-total ratios (NTR) — representing the fraction of newly synthesized RNA — were estimated using Grand-SLAM 2.0.7 (89) which models T-to-C conversion rates using a beta-binomial mixture framework that explicitly corrects for sample-specific background mismatch rates (ε) and labelling efficiencies (α). The analysis was performed on protein coding or long non-coding biotypes from GRCh38 GENECODE annotation v43. Reads were trimmed of 10nt in both 3’ and 5’ to exclude potential artefacts. Downstream data analysis and visualization was performed using grandR (90) and DEseq2 (91) R packages. Raw count matrices were generated and pre-filtered using grandR, only genes with more than 100 total reads in at least one condition were retained. Differential expression for OLD, NEW, and TOTAL RNA fractions was assessed independently using the model ∼ replicate + condition, with mock as reference. Changes in RNA stability were assessed by combining OLD and NEW count matrices in a DESeq2 interaction model: ∼ replicate + fraction + condition + fraction:condition, where fraction (new or old). The interaction term estimates the change in the OLD/NEW ratio between conditions, interpreted as a stability effect. Log₂ fold-change (LFC) shrinkage was applied using apeglm for single-coefficient contrasts and ashr for multi-coefficient contrasts. Statistical decisions used unshrunken Wald test p-values with Benjamini–Hochberg correction. Genes were then classified using a hierarchical, stability-first scheme (Figure S9A). Genes were considered stability-regulated when the interaction term was significant (padj < 0.05, |Δ LFC| ≥ 1) and the OLD fraction changed significantly in the concordant direction (padj < 0.05, |OLD LFC| ≥ 1), a requirement that excludes ratio changes driven solely by a transcriptional burst; these were subdivided as pure or transcription-associated according to whether |NEW LFC| was ≤ 0.25 or > 0.25. Remaining genes were classified as transcriptionally up- or down-regulated when the NEW fraction changed significantly (padj < 0.05, |NEW LFC| ≥ 1), and all others assigned to the “other” category. Gene set enrichment analysis (GSEA) was performed using ClusterProfiler (92) with ranked gene lists derived from shrunken LFCs. Gene sets were retrieved from MSigDB via msigdbr (HALLMARK, KEGG legacy pathways, GO Biological Process, Molecular Function, and Cellular Component) (93). Minimum and maximum gene set sizes were 10 and 500, respectively. Adjusted p-values (Benjamini–Hochberg) < 0.05 were considered significant. The over-representation analysis (ORA) performed on gene lists with WebGestalt tool (94) using the KEGG and GO (BP, CC, MF) databases. The miRNA-target enrichment analysis was performed on a gene list corresponding to stabilized transcripts using MIENTURNET tool (95) and the miRTarbase database of experimentally validated miRNA-target interactions (96) using a minimum 2 interactions and ranked by FDR. For the miRNA seed site analysis, transcripts were stratified by predicted miR-17∼92 seed-site type in their 31 UTR (8mer, 7mer-m8, 7mer-A1, or no site), following TargetScan conventions (97), with site types assigned hierarchically and mutually exclusively. Empirical cumulative distributions of the shrunken log₂ old:new RNA ratio were compared across site-type classes using two-sided Kolmogorov–Smirnov tests against the no-site reference. miR-21-5p and a random heptamer (GAUCCAG) served as negative controls. All the analyses and graphical representations were performed in R (version 4.5) using ggplot2 and above indicated package.

### miRNA sequencing data analysis

Small RNA reads from three independent experiments were provided pre-trimmed and UMI-corrected, with a size distribution peaking at 22 nucleotides, consistent with mature miRNA length. Identical reads were collapsed with mapper.pl from miRDeep2 (v2.0.1) (98), removing non-canonical bases (-j). miRNAs were quantified with miRDeep2 quantifier.pl against human hairpin and mature sequences from miRBase v22.1 (99). Reads were mapped to hairpin precursors with no mismatches allowed (-g 0), so that single-nucleotide differences between paralogous mature miRNAs allow them to be discriminated. Reads mapping to more than one precursor locus were discarded (-U). Counts falling within 2 nucleotides upstream and 5 nucleotides downstream of each annotated mature sequence were summed across precursor loci per mature miRNA. For genome-browser visualization, reads were aligned to the human reference genome (GRCh38) with Bowtie (v1.3.1; (100) using the same stringency (-v 0, -m 1, --best --strata). Differential expression was analyzed with DESeq2 (v1.42; (91) in R, using a single object containing all three conditions (invaded, bystander, mock) to ensure consistent normalization and dispersion estimation. Log₂ fold changes were shrunk with apeglm, and differentially expressed miRNAs were defined by a Benjamini–Hochberg adjusted p-value < 0.05 and |log₂ fold change| ≥ 1. Mature miRNA abundance bar charts were plotted from read counts normalized by the DESeq2 median-of-ratios size-factor method. All the analyses and graphical representations were performed in R (version 4.5) using ggplot2 and above indicated package.

### Transcription inhibition assay

HCT-8 cells were grown in 6-well plates to 90% confluence on the day of infection. Three hours before infection, the medium was replaced with fresh medium containing 125 nM triptolide (#97539, Cell Signaling Technology) (61). Infection was carried out as described above, maintaining 125 nM triptolide throughout the experiment, and cells were collected for RNA extraction and RT-qPCR analysis at the indicated time points. Transcript abundance was expressed relative to time point t = −1 h and normalized to RPLP0 levels. The experiment was performed in three biological replicates. Graphs were generated in Prism (GraphPad) and in R. Half-lives were estimated by one-phase decay non-linear regression with Y0 constrained to 1, the plateau constrained to 0 and weighting by 1/Y^2^, the three replicate values of each time point being fitted as individual points; these values are indicative only and were used for relative comparison between conditions rather than as absolute measurements of transcript stability. For each transcript the ratio of the two half-lives was computed, and the ratios obtained for the stabilized and for the destabilized transcripts were compared by unpaired t test on log-transformed values.

### RT-qPCR analysis of gene expression

Total RNA was extracted using TRI Reagent (MRC) according to the manufacturer’s protocol. After verification of RNA integrity on an agarose gel, 2 µg of total RNA was treated with ezDNase (Thermo Fisher Scientific) and reverse transcribed with SuperScript IV reverse transcriptase (Thermo Fisher Scientific) using oligo(dT) primers for mRNAs or random nonamer (dN9) primers for non-polyadenylated RNAs, according to the manufacturer’s protocol. Reverse transcription of miRNAs was performed using the Mir-X miRNA First-Strand Synthesis Kit (Takara Bio) according to the manufacturer’s recommendations. Quantitative PCR (qPCR) was performed on a CFX Opus 384 system (Bio-Rad) using Takyon No ROX SYBR 2X MasterMix blue dTTP (Eurogentec) with the primers listed in Table S15, under the fast-cycling conditions recommended by the manufacturer. Each reaction was run in triplicate. Relative quantification was performed using the ΔΔCt method in CFX Maestro software (Bio-Rad), using U6 as a reference for miRNAs and RPLP0, RPLP1 or ATP5F for mRNAs, as indicated in the figure legends.

### Confocal microscopy imaging

HCT-8 cells were grown in 6-well plates on glass coverslips. The *Sf2a-GFP* infections were performed as described above. At the desired time point, the cells were washed 3 times with PBS and fixed for 15 min at RT with PFA 4% (15714, Euromedex) in PBS. The fixation was quenched with 0.1M glycine in PBS for 5 min. Cells were permeabilized with 0.1% triton for 3 min, washed 2 times with PBS and incubated for 30 minutes with PBS containing 1µg/mL Hoechst 33342 (B2261, Sigma Aldrich) and 1:400 Phalloidin, CF®594 (00045-T, Biotium). The slides were mounted using Shandon™ Immu-Mount™ medium. Samples were imaged on Zeiss LSM 780 confocal microscope using ZEN software. The images were analyzed using Fiji software (101).

### Epifluorescence microscopy imaging

Cells were cultured in 12-well or 6-well plate vessels and infected with *Sf2a-GFP* as described above. If a fixation was required, the cells were washed 3 times with PBS and fixed for 15 min at RT with PFA 4% (15714, Euromedex) in PBS. Nuclei were stained with 1µg/mL DAPI( 1050-A, Euromedex) 0.1% triton in PBS for 10 min at room temperature. Fluorescence imaging of living cells and fixed cells was performed on EVOS M7000 Imaging System (Thermo Fisher Scientific). The images were analyzed using Fiji software (101). Automated counting of *S. flexneri* invaded cells was performed using Cellprofiler (102).

### Northern blot

Northern blotting of low-molecular-weight RNA was performed as described in (70). Briefly, 2–5 µg of total RNA was resolved on a 15% denaturing polyacrylamide gel, transferred to a Hybond-NX (GE Healthcare) membrane and crosslinked with EDC (Sigma Aldrich). Membranes were hybridized with ³²P end-labeled miRNA-specific DNA oligonucleotide probes (Table S15), and U6 snRNA was used as a loading control. Blots were exposed for 1–2 days on a phosphor imaging plate (Fujifilm) and revealed on a Typhoon FLA 7000 scanner (GE Healthcare). Membranes were hybridized successively with different probes after stripping in boiling 0.1% SDS, with exposure verification between rounds.

### miRNA reporter assay

The reporter plasmid pNG161 was derived from the dual-fluorescence reporter described by (62) (Addgene #82477), with modifications. A PEST destabilization sequence, which shortens protein half-life (103), was added to the C-terminus of both mCherry and Citrine by Gibson assembly. The two fluorescent proteins are expressed in opposite orientations from two separate PGK promoters. Citrine carries a BamHI/NheI cloning site in its 31UTR for insertion of miRNA binding sites (MBS). An MBS perfectly complementary to miRNAs of the miR-17∼92 cluster was inserted using annealed oligonucleotides, and the plasmid was verified by whole-plasmid sequencing. The corresponding empty reporter, without MBS, was used as a control. The reporter construct was validated with HCT-116 cells in 12-well plates by co-transfecting 1 µg of plasmid with 50 pmol of miRNA inhibitor (Table S15) using Lipofectamine 2000 (Thermo Fisher Scientific) according to the manufacturer’s protocol, followed by flow cytometry analysis 48 h post-transfection.

For infection experiments, HCT-8 cells were grown in 6-well plates and transfected with 5 µg of reporter plasmid (Table S15) using Lipofectamine 3000 as described above, 24 h before infection. Cells were then infected at MOI 40 *with Shigella flexneri 2a* expressing BFP (Sf2a-BFP), used in place of the GFP strain to avoid spectral overlap with Citrine. Cells were collected 6 h post-infection by trypsinization and fixed with 4% PFA (EM-15714, Euromedex) for 15 min. Cells were analyzed on a FACSCelesta cell analyzer (BD Biosciences) and data were processed with Floreada.io using the gating strategy shown in Figure S11C. The Citrine/mCherry fluorescence ratio was calculated in the double-positive cell population, in infected (BFP-positive) and bystander (BFP-negative) cells. All experiments were performed in three independent replicates.

### CRISPR-mediated gene activation and gene knockout

CRISPR-mediated gene activation (CRISPRa) of *MIR17HG* in HCT-8 cells was performed using the Synergistic Activation Mediator (SAM) system, based on catalytically inactive Cas9 (dCas9). dCas9-VP64 was expressed from the dCas9-VP64_Blast lentiviral vector (Addgene #61425; (104), and transduced cells were selected with 10 µg/mL blasticidin (30-100-RB, Corning); dCas9-VP64 expression was verified by western blot. Guide RNAs targeting the *MIR17HG* promoter, or a non-targeting control sgRNA (Table S15), were cloned into the pXPR_502 lentiviral vector (Addgene #96923;(105)), which produces a tracrRNA containing 2× PP7 and 2× MS2 aptamers and also expresses the PP7-p65-HSF1 transcriptional activator; transduced cells were selected with 1 µg/mL puromycin (UP9200-A, Euromedex). Transcriptional up-regulation was measured by RT-qPCR. Cells were maintained under selection throughout, and antibiotics were removed 2 days before *Shigella* infection.

CRISPR-Cas9 mediated gene knockouts were generated using a paired-sgRNA strategy as described by (106), with sgRNA positions and the resulting deletions shown in Figure 8A. sgRNAs (Table S15) were cloned into pX459, which also expresses SpCas9 (Addgene #62988). Two plasmids expressing a pair of sgRNAs were co-transfected into HCT-8 cells as described above, and cells were transiently selected 24 h post-transfection for 48 h with 2 µg/mL puromycin. Single knockout clones were isolated by serial dilution, and deletions were identified by PCR genotyping on genomic DNA from selected clones, using Phusion Plus Green Master Mix and the primers listed in Table S15. Two structurally distinct deletions were generated with different sgRNA pairs, targeting either the cluster or the host gene promoter, to exclude off-target effects.

Knockouts were also generated by lentiviral transduction of HCT116 cells stably expressing SpCas9 (lentiCas9-Blast, Addgene #52962) with sgRNAs (Table S15) cloned into the puromycin-resistant pLentiguide vector (Addgene #52963 ). Cells were selected with 1 µg/mL puromycin and 10 µg/mL blasticidin. Single clones were isolated to obtain homogenous monoclonal line and a control line generated using nontargeting control sgRNA. Transfections and transductions were performed as described above.

For rescue experiments, the full miRNA cluster from *MIR17HG* was amplified with the primers listed in Table S15 and cloned into the doxycycline-inducible lentiviral vector pNG165, derived from pCW57.1 (Addgene #41393). Both knockout lines were transduced with this construct and selected with 2 µg/mL puromycin. The ectopic expression was induced with 2 µg/mL doxycycline for 2 days before infection, with doxycycline washed out at the time of infection; uninduced cells were analyzed in parallel as a control. miRNA expression was verified by RT-qPCR.

### Western blot

Protein extracts were prepared in 1X RIPA buffer (ab156034, abcam) or RIPA buffer without SDS (20-188, Merck). Protein concentration was determined using BCA Protein Assay (Pierce). Standard SDS-PAGE was performed using 10% polyacrylamide gel and transfert on nitrocellulose 0.45 µm membrane on a Biorad Miniprotean devise (Biorad). Immunodetection was performed using primary antibodies listed in Table S15, and revealation using HRP coupled secondary antibodies on a ChemiDoc system( Biorad).

### Flow cytometry analysis of infected cells

At the desired time point, infected HCT-8 cells were detached with trypsin (Gibco) and fixed for 15 min at room temperature in 4% PFA (15714, Euromedex) in PBS. Fixed cells were washed and resuspended in fresh PBS for analysis on a FACSCelesta cell analyzer (BD Biosciences), and data were processed with Floreada.io using the gating strategies shown in Figure S12G (GFP-expressing bacteria) and Figure S12D (dsRed-TIMER-expressing bacteria). Non-infected cells were used as a negative gating control, and the percentage of fluorescent cells was taken as the percentage of invasion. For Sf2a expressing the dsRed-TIMER molecular clock (63), the green:red fluorescence ratio was calculated for each selected cell, where green fluorescence reports newly synthesized protein and orange/red fluorescence reports matured protein. A low green:red ratio therefore indicates slowly replicating bacteria, whereas a high ratio indicates fast replication.

### Gentamicin protection assay

HCT-8 cells were infected in 6-well plates at MOI 5 or 10 as described above. Cells were treated for 1 h with 100 µg/mL gentamicin, washed three times with PBS and maintained in medium containing 10 µg/mL gentamicin (107, 108). At the desired time point, cells were washed three times with PBS 1X. Cells were directly lysed in wells using 500 µL of 0.22 µm-filtered PBS containing 0.2% Triton X-100 and incubated for 15 min on ice. Serial 1:10 dilutions were prepared from 50 µL of lysate in PBS in 96-well plates, and 10 µL of each dilution was spotted in triplicate on LB agar plates and incubated overnight at 37 °C. Colony-forming units (CFU) were counted from two different dilutions per spot and converted back to the initial concentration for each sample and time point. Three to four independent experiments were performed.

### Plaque assay

HCT-8 cells were grown to confluence in 6-well plates and infected with Sf2a-GFP as described above at MOI 0.001, using three wells per condition. After spinoculation and incubation, extracellular bacteria were removed by three PBS washes and cells were immediately overlaid with DMEM (10% FBS, without penicillin-streptomycin) containing 25 µg/mL gentamicin and 0.5% agarose, prepared from 2× DMEM and 1% molten agarose mixed immediately before pouring. Cells were incubated for 72 h at 37 °C in 5% CO₂. Plaques were visualized as areas of Sf2a-GFP fluorescence, reflecting bacterial spreading through the monolayer. Whole wells were scanned on an EVOS M7000 fluorescence microscope (Thermo Fisher Scientific) with a 10× objective, and the stitched images were analyzed using a Fiji/CellProfiler pipeline to identify plaques and measure their number and area.

### SINV infection and live-cell imaging

Plasmids carrying the GFP-SINV genomic sequence under thre control on T7 promoter were linearized and used as a template for in vitro transcription with the mMESSAGE mMACHINE capped RNA transcription kit (Ambion, Thermo Fisher Scientific), as described in (109). Viral stocks were prepared in BHK-21 baby hamster kidney cells and titrated by plaque assay on Vero cells. HCT-8 WT, KO1 and KO2 cells were seeded in 12-well plates at 50,000 to 100,000 cells per well and infected with SINV-GFP at MOI 0.1 or 1; uninfected cells were used as controls. GFP fluorescence and phase contrast were imaged on a CellCyte X automated live-cell imaging system (Discover Echo), acquiring 12 images per well with a 10× objective every 3 h for 48 h. The relative GFP fluorescence area was determined with CellCyte Studio software. Results are from four biological replicates.

### Statistical analysis

All the transcriptomics and proteomics statistical analysis indicated in figure legends were performed in R (version 4.5) within custom data analysis scripts. Other statistical analysis indicated in figure legends were done using GraphPad prism software.

## AUTHORS’ CONTRIBUTIONS

RH performed experiments, analyzed and interpreted the data. NB performed experiments and analyzed the data. JC, PH and JF performed MS analysis. BM provided expertise and bacterial strains. EG performed experiments and provided expertise. RPN conceived, designed, supervised the study, performed experiments, secured funding and wrote the manuscript. All authors have read and approved the final version.

## ACKNOWLEDGMENTS

We are thankful to Béatrice Roche for sharing the pBR08 plasmid for fluorescent protein expression in *Shigella* strains. We thank BGI Genomics (Shenzhen/Hong Kong) for sequencing services.

## SUPPLEMENTARY INFORMATION

Table S1 – Proteomics data: Differential expression of INPUT samples infected vs non-infected.

Table S2 – Proteomics data: Differential expression of OOPS samples infected vs non-infected.

Table S3 – Slam-seq data: Differential expression of invaded (GFP+) vs non-infected (mock) protein coding transcripts in total, new and old RNA.

Table S4 – Slam-seq data: Differential expression of bystander (GFP-) vs non-infected (mock) protein coding transcripts in total, new and old RNA.

Table S5 – Slam-seq data: Differential expression of invaded (GFP+) vs bystander (GFP-) protein coding transcripts in total, new and old RNA.

Table S6 – Slam-seq data: Differential expression of invaded (GFP+) vs non-infected (mock) Long non-coding RNA transcripts in total, new and old RNA.

Table S7 – Slam-seq data: Differential expression of bystander (GFP-) vs non-infected (mock) Long non-coding RNA transcripts in total, new and old RNA.

Table S8 – Slam-seq data: Differential expression of invaded (GFP+) vs bystander (GFP-) Long non-coding RNA transcripts in total, new and old RNA.

Table S9 – Slam-seq data: Abundance of all protein coding genes in all conditions in TPM. Table S10 – small-RNA-seq data: Normalized Abundance of all miRNAs across all samples: non-infected (mock), invaded (GFP+) and bystander (GFP-).

Table S11 – small-RNA-seq data: Differential expression of invaded (GFP+) vs non-infected (mock) miRNAs.

Table S12 – small-RNA-seq data: Differential expression of invaded (GFP+) vs bystander (GFP-) miRNAs.

Table S13 – miRNA enrichement: Target enrichment analysis on the set of stabilized protein coding transcripts using Mienturnet and miRTarbase.

Table S14 – miRNA enrichement: Target enrichment analysis on the set of stabilized protein coding transcripts using Mienturnet and TargetScan.

Table S15 – Supplementary table listing primers, plasmids and materials used in this study.

## DATA AVAILABILITY

Raw sequencing data for total and small RNA have been deposited in the GEO repository under accession number XXXXXXX (Reviewer token XXXXXXXXX) and XXXXXXXX (Reviewer token XXXXXXXXX).

The mass spectrometry proteomics data have been deposited to the ProteomeXchange Consortium via the PRIDE (110) partner repository with the dataset identifier XXXXXXX and XXXXXXX. (Reviewer Token: XXXXXXXXXXXXXX).

## Supplementary figure legends

**Figure S1: Differential abundance analysis of the OOPS experiment in S. flexneri-infected HCT-8 cells. A –** Representative microscopy image showing the infection rate of HCT-8 cells infected with Shigella flexneri 2a expressing GFP (Sf2a-GFP) at MOI 200, 4 h post-infection, for the OOPS experiment. Scale bar, 100 µm. **B,C –** Half-violin plots with overlaid box plots showing the Z-score distributions of three protein categories — RNA-binding proteins (red), glycoproteins (orange) and all remaining detected proteins (Other, gray) — in both the cytosolic extract (INPUT) and the RBP-enriched proteome (OOPS), in Non-infected (Non-INF, C ) and Infected (INF, D) samples. Half-violins represent the kernel density estimate of the full distribution; boxes show the interquartile range (IQR) with the median as a central line, and whiskers extend to 1.5× IQR. Two-sided Wilcoxon rank-sum p-values and ΔmZS values (versus Other) are annotated above each category. RNA-binding protein and glycoprotein lists correspond to UniProt/Swiss-Prot entries annotated with GO:0003723 and the CARBOHYD feature, respectively. **D –** Volcano plots of log_2_ fold change (x-axis) against −log_10_(q-value, Benjamini–Hochberg adjusted) (y-axis) for OOPS proteins in INF versus non-INF samples (Table S2). Each dot represents one protein, with dot size proportional to the median log_2_ abundance across all observed replicates. Significantly regulated proteins (q < 0.05 and |LFC| ≥ 1) are colored by −log_10_ (q-value) according to the indicated color scale (yellow, most significant); non-significant proteins are shown in gray. Open pink circles indicate *S. flexneri* proteins. Labeled proteins are the most significantly regulated in each direction. Dashed lines indicate the significance thresholds. **E -** Volcano plot of log_2_ fold change (x-axis) against −log_10_(q-value, Benjamini–Hochberg adjusted) (y-axis) for INPUT proteins in INF versus non-INF samples (Table S1). Each dot represents one protein, with dot size proportional to the median log_2_ abundance across all observed replicates. Significantly regulated proteins (q < 0.05 and |LFC| ≥ 1) are colored by −log_10_(q-value) according to the indicated color scale (yellow, most significant); non-significant proteins are shown in gray. Open red circles indicate annotated RNA-binding proteins (UniProt GO:0003723). Labeled proteins are the most significantly regulated in each direction, together with significantly up-regulated secreted *S. flexneri* proteins. Dashed lines indicate the significance thresholds.

**Figure S2: Gene set enrichment analysis of the OOPS experiment in S. flexneri-infected HCT-8 cells.** Gene set enrichment analysis (GSEA) performed against the MSigDB Gene Ontology Molecular Function collection on Z-score-ranked proteomes: non-infected total cytosolic extract (INPUT) (**A**), infected INPUT (**B**), non-infected RBP-enriched fraction (OOPS) (**C**) and infected OOPS (**D**). Lollipop plots show the top significantly enriched (NES > 0) and depleted (NES < 0) gene sets (FDR < 0.05). Dot color represents −log_10_(FDR) on the indicated color scale; dot size encodes the number of genes contributing to the enrichment. The dashed vertical line at NES = 0 separates enriched from depleted gene sets.

**Figure S3: Differential abundance of RNAi related proteins in OOPS and INPUT samples. A,B –** Volcano plots of log_2_ fold change (x-axis) against −log_10_(q-value, Benjamini–Hochberg adjusted) (y-axis) for OOPS (A) and INPUT (B) proteins in INF versus non-INF samples (Table S1, Table S2). Each dot represents one protein, with dot size proportional to the median log_2_ abundance across all observed replicates. Significantly regulated proteins (q < 0.05 and |LFC| ≥ 1) are colored by −log_10_(q-value) according to the indicated color scale (yellow, most significant); non-significant proteins are shown in gray. Open red circles indicate annotated RNA-binding proteins (UniProt GO:0003723). Labeled proteins are proteins related to the miRNA biogenesis and RNAi pathways. Dashed lines indicate the significance thresholds.

**Figure S4: Impact of 4-Thiouridine on HCT-8 cells and cell sorting strategy. A –** Representative confocal microscopy images of non-infected HCT-8 cells grown for 4 h with 100 µM 4-thiouridine (4sU). Nuclei are stained with Hoechst (blue) and actin with phalloidin (red). No change in cell morphology or density was observed relative to untreated cells. Cells grown without 4sU (0 µM) served as a control. Scale bar, 10 µm. **B –** Representative fluorescence microscopy images of HCT-8 cells infected at MOI 40 with GFP-expressing Shigella flexneri 2a (Sf2a-GFP, green) in the presence or absence of 100 µM 4sU for 4 h. 4sU does not affect infection efficiency. Cells were imaged by phase-contrast microscopy. Scale bar, 100 µm. **C –** Gating strategy used for fluorescence-activated cell sorting (FACS) of GFP-positive (GFP+) invaded cells and GFP-negative (GFP−) bystander cells. Single cells were gated on FSC/SSC parameters, and fluorescence was analyzed using the PE-A (autofluorescence) and FITC-A (GFP) channels. Non-infected cells were used as a negative fluorescence control. Post-sort purity controls were performed for each sorted sample.

**Figure S5: Metabolic labeling and quality control of RNA from FACS-sorted cells. A –** Dot blot detection of 4sU incorporated into labeled RNA showing that the infection does not alter labeling efficiency. Total RNA was extracted from HCT-8 cells treated for 4 h with 0, 100 or 200 µM 4sU, either following Sf2a-GFP infection (MOI 40) or in non-infected cells (MOI 0). Incorporated 4sU was biotinylated using MTSEA biotin-XX, and 250 ng of modified total RNA was spotted onto a Nylon-N+ membrane and revealed by chemiluminescence using streptavidin-HRP. Biotinylated RNA oligonucleotides (2.5, 25 and 250 ng) were used as detection controls. **B –** Alkylation control reaction performed with free 4sU in parallel to the labeled RNA treatment, to validate the conversion. Absorption spectra of 4sU before and after treatment with iodoacetamide (IAA). The absorbance maxima of 4sU and alkylated 4sU (*4sU) are indicated. **C,D –** Bioanalyzer (Agilent Technologies) chip electrophoresis (RNA 6000 Nano kit) of total RNA extracted from glyoxal-fixed non-infected mock and FACS-sorted cells (C) and after alkylation treatment (D). Virtual gels show the integrity of the 18S and 28S ribosomal RNA peaks. RNA Integrity Numbers (RIN) are indicated for each sample. The RNA size ladder is shown on the left.

**Figure S6: SLAM-seq sequencing quality control and analysis. A –** Scheme of the data processing workflow used to analyze the SLAM-seq data. **B –** Normalized read coverage across 3,802 housekeeping genes (RSeQC BED annotation), computed with RSeQC from HISAT-3N-aligned reads mapped to the human GRCh38 reference genome. Biological replicates are shown for invaded (GFP+), bystander (GFP−) and non-infected (mock) conditions. **C –** Mismatch profiles across read positions (51 to 31) for all sequenced and HISAT-3N-aligned libraries. Individual biological replicates (rep1, rep2, rep3) and experimental conditions (invaded, bystander and non-infected) are shown in separate panels. The y-axis represents the log₁₀(mismatch count + 1) transformation. Colors indicate each possible nucleotide mismatch type. T→C (yellow) and A→G (blue) substitutions correspond to the 4sU conversion signal. **D,E–** Principal component analysis (PCA) of size-factor-normalized total RNA counts across all nine samples, for reads annotated to protein-coding genes (D) or long non-coding genes (E). Each dot represents one biological replicate, colored by condition (invaded, GFP+, green; bystander, GFP−, red; mock, gray). The percentage of variance explained by each principal component is indicated on the respective axis. **F,G –** Probabilities of observing T→C mismatches in old and new RNA for each sample, estimated with GRAND-SLAM for reads annotated to protein-coding genes (F) and long non-coding genes (G). **H,I –** Estimated total percentage of new RNA in each sample, obtained with GRAND-SLAM for protein-coding (H) or long non-coding (I) annotated genes.

**Figure S7: Steady-state protein-coding transcriptome comparison of S. flexneri-invaded versus bystander cells. A –** Volcano plot of the pairwise comparison of total RNA, invaded versus bystander cells (Table S5). Each point represents one gene. Dashed lines indicate the significance (adjusted p-value (padj) = 0.05) and effect-size (|log₂FC| = 1) thresholds. Significant genes are colored by −log₁₀(padj) according to the indicated color scale (dark, lower significance; bright, higher significance); non-significant genes are shown in gray. Axes are capped at |log₂FC| = 6 and −log₁₀(padj) = 300. The most significant genes are labeled, and the numbers of up-regulated (red) and down-regulated (blue) genes are indicated. **B –** Gene set enrichment analysis (GSEA) of this comparison against the KEGG pathway gene set collection (MSigDB). Lollipop plot shows the top 10 significantly enriched (NES > 0) and depleted (NES < 0) gene sets (FDR < 0.05). Dot color represents −log₁₀(FDR) on the indicated color scale; dot size encodes the number of genes contributing to the enrichment. The dashed vertical line at NES = 0 separates enriched from depleted gene sets.

**Figure S8: Steady-state long non-coding RNA transcriptome comparison of S. flexneri-invaded, bystander and non-infected cells.** Volcano plots of pairwise comparisons of total RNA: invaded versus non-infected cells (**A**, Table S6), bystander versus non-infected cells (**B**, Table S7) and invaded versus bystander cells (**C**, Table S8). Each point represents one gene. Dashed lines indicate the significance (adjusted p-value (padj) = 0.05) and effect-size (|log₂FC| = 1) thresholds. Significant genes are colored by −log₁₀(padj) according to the indicated color scale (dark, lower significance; bright, higher significance); non-significant genes are shown in gray. Axes are capped at |log₂FC| = 6 and −log₁₀(padj) = 50. The most significant genes are labeled, and the numbers of up-regulated (red) and down-regulated (blue) genes are indicated.

**Figure S9: Changes in old and new RNA abundance in protein-coding transcriptome of S. flexneri-invaded versus bystander cells. A -** Hierarchical decision flowchart implementing the classification scheme, based on the fraction × condition interaction term from DESeq2 (design ∼ replicate + fraction + condition + fraction:condition). Changes occurring in invaded versus bystander cells are compared in the old RNA fraction (OLD), the new RNA fraction (NEW) and the old:new ratio (Δ) to assign each gene to one of seven categories: stabilized, stabilized + transcriptional, destabilized, destabilized + transcriptional, transcriptional up, transcriptional down, and other. Stability classes are evaluated first and take priority over transcriptional classes. A gene is stability-regulated when the Δ term is significant (padj < 0.05, |Δ LFC| ≥ 1) and the OLD fraction changes significantly in the concordant direction (padj < 0.05, |OLD LFC| ≥ 1), and is assigned to the pure or transcription-associated sub-category according to whether |NEW LFC| is ≤ 0.25 or > 0.25. Genes not meeting these criteria are classified as transcriptionally up- or down-regulated when the NEW fraction changes significantly (padj < 0.05, |NEW LFC| ≥ 1); all remaining genes are assigned to “other”. padj, adjusted p-value; LFC, log₂ fold change; NS, non-significant**. B, C** – Volcano plots of new RNA (B) and old RNA (C), invaded versus bystander cells (Table S5). Each point represents one gene. Dashed lines indicate the significance (padj = 0.05) and effect-size (|log₂FC| = 1) thresholds. Significant genes are colored by −log₁₀(padj) according to the indicated color scale (dark, lower significance; bright, higher significance); non-significant genes are shown in gray. Axes are capped at |log₂FC| = 6 and −log₁₀(padj) = 200; genes beyond these limits are plotted at the axis boundary. Representative significant genes are labeled, and the numbers of up-regulated (red) and down-regulated (blue) genes are indicated. In C, genes classified as stabilized are additionally marked with an open blue circle and genes classified as destabilized with an open amber circle; only genes that are both stability-regulated by the Δ model and significantly changed in old RNA are highlighted. **D-**Stacked bar plots showing gene expression abundance (TPM) calculated from the old (gray) and new (red) RNA fractions (Table S9) for invaded, bystander and non-infected cells. Bars show the mean of three replicates and error bars the standard deviation. Representative genes from the transcriptionally up-regulated and transcriptionally down-regulated categories are shown. **E –** Over-representation analysis (ORA) performed with WebGestalt (94) on the lists of stabilized and destabilized genes identified in invaded versus bystander cells, using the KEGG and GO (BP, CC, MF) databases. The three most significantly enriched terms are shown for each category. The y-axis represents −log₁₀(FDR). **F, G –** Relative expression, measured by RT-qPCR, of six transcripts identified as stabilized and two identified as destabilized by metabolic labeling (F) and of MYC, a control transcript with a short half-life which is unaffected by the infection (G). Expression was measured over a time course in non-infected (MOI 0, gray) and Sf2a-GFP-infected (MOI 40, green) HCT-8 cells treated with 125 nM triptolide 3 h before infection. Expression is normalized to RPLP0 levels and to mRNA levels one hour before infection (t = −1). Error bars correspond to the standard deviation of three replicate experiments Half-lives (HL) were estimated by one-phase decay non-linear regression with Y0 constrained to 1, the plateau constrained to 0 and weighting by 1/Y^2^, the three replicate values of each time point being fitted as individual points; these values are indicative only and were used for relative comparison between conditions rather than as absolute measurements of transcript stability. The ratios of these half-lives and their statistical comparison are shown in Figure 4F.

**Figure S10: Analysis of miRNA expression in S. flexneri-infected HCT-8 cells. A–C** – Sequences of mature guide-strand miRNAs from the miR-17∼92 (A), miR-106a∼363 (B) and miR-106b∼25 (C) clusters, obtained from miRBase. Seed sequences are indicated with a color code. **D–F** – IGV genome browser views of normalized total read coverage, in counts per million (CPM), across the C19MC cluster encoding miR-512-527 families (D), the MIR106AHG gene encoding miR-106a∼363 (E) and the MCM7 intron encoding miR-106b∼25 (F), in non-infected, bystander and invaded cells. Triplicate tracks are overlaid for each condition. **G, H** – Volcano plots of differential miRNA expression between invaded and non-infected cells (G) and between invaded and bystander cells (H). Each point represents one miRNA. The x-axis shows the apeglm-shrunken log₂ fold change; the y-axis shows the Benjamini–Hochberg adjusted p-value (−log₁₀ scale). Dashed vertical lines mark the |log₂FC| ≥ 1 threshold and the dashed horizontal line marks adjusted p-value = 0.05. Significantly up-regulated miRNAs (log₂FC > 1, padj < 0.05) are shown in red, significantly down-regulated miRNAs (log₂FC < −1, padj < 0.05) in blue, and non-significant miRNAs in gray. The 20 most significant differentially expressed miRNAs are labeled. The numbers of significantly up- and down-regulated miRNAs are annotated in the upper corners. **I –** Northern blot showing miRNA accumulation in HCT-8 cells, non-infected or infected with Sf2a-GFP at MOI 40, at different time points of infection (0 to 6 h). Probed miRNAs are indicated. U6 levels serve as a loading control. **J –** Bar charts showing the mean normalized expression of miR-106b∼25 guide-strand miRNAs. For each miRNA, bars represent the mean DESeq2 size-factor-normalized read count across biological replicates (n = 3) in non-infected (red), bystander (gray) and invaded (green) cells. Error bars represent the standard error of the mean (SEM), and individual replicate values are overlaid as dots. The y-axis uses a pseudo-logarithmic scale [pseudo-log₁₀(x + 1)].

**Figure S11: Flow cytometry analysis of miRNA activity using a fluorescent reporter. A -** Heatmap of log₁₀ protein abundance for selected miRNA pathway proteins across three replicates of the cytosolic extract (INPUT) samples, in infected (INF) and non-infected (non-INF) conditions (Figure 1A;1D; Table S1). Abundance is shown on a continuous color scale (dark purple, low; yellow, high); gray cells indicate proteins not detected. Data were acquired by data-independent acquisition (DIA), and abundance values are log_2_-transformed intensities as reported by DIA-NN. **B -** Validation of the fluorescent reporter by co-transfection with miRNA inhibitors. The empty reporter and the reporter carrying a miR-17-5p binding site (MBS) were co-transfected with 50 pmol of inhibitor targeting miR-17-5p (anti-miR-17), all miR-17∼92 cluster miRNAs (anti-miR-MIX) or a non-targeting control, or transfected alone (mock). Bars show the geometric mean of the Citrine:mCherry fluorescence ratios. Anti-miR-17 and anti-miR-MIX, but not the non-targeting control, increase the ratio of the MBS reporter, with no effect on the empty reporter. Inhibitor sequences are listed in Table S15. **C –** Gating strategy used for flow cytometry analysis of reporter-transfected cells. Single cells were gated on FSC/SSC parameters, and fluorescence was analyzed using the PE-CF594-A (mCherry) and FITC-A (Citrine) channels; non-transfected cells were used as a negative fluorescence control. Double-positive (Citrine+ mCherry+) cells were then gated on BFP fluorescence to define invaded (BFP+) and bystander (BFP−) populations. For each cell, Citrine fluorescence was normalized to mCherry (Citrine:mCherry ratio), and the geometric mean of all measurements was calculated for each of three replicate experiments. **D -** Geometric mean of the Citrine:mCherry ratios in non-infected (red), bystander (gray) and invaded (green) cells for each reporter construct, without normalization to the empty control vector (normalized ratios, Figure 5G). Error bars represent the standard deviation of three replicate experiments.

**Figure S12: Characterization of MIR17HG overexpression lines and infection analysis by flow cytometry. A –** Immunodetection of dCas9-VP64 (approximately 170 kDa) in total protein extracts from HCT-8 cells transduced with the dCas9-VP64_Blast lentiviral vector (Addgene #61425; HCT-8 dCas9-VP64). Wild-type HCT-8 cells were used as a negative control. Antibodies are listed in Table S15. **B –** RT-qPCR analysis of MIR17HG expression in stable HCT-8 cell lines expressing dCas9-VP64, the PP7-p65-HSF1 transactivator and either sgRNAs targeting the MIR17HG promoter (CRISPRa-MIR17HG) or non-targeting sgRNAs (CRISPRa-NTC). Relative expression was calculated using RPLP1 and ATP5F as reference genes. MIR17HG expression was assessed with primers targeting the miR-17-92 cluster region or the 3’ region of the MIR17HG transcript. Error bars represent the standard error of the mean of three technical replicates. **C –** Gating strategy used for flow cytometry analysis of HCT-8 cells invaded by Sf2a-GFP, shown for CRISPRa-NTC cells infected at MOI 10 for 1 h. Single cells were gated on FSC/SSC parameters and fluorescence was analyzed using the FITC-A (GFP) channel; non-infected cells (MOI 0) were used as a negative fluorescence control. The percentage of GFP-positive cells corresponds to the percentage of invaded cells. **D -** Relative expression, measured by RT-qPCR, of miR-17∼92 cluster miRNAs in HCT-8 cells ectopically expressing the full cluster from a doxycycline-inducible promoter (pNG165). RNA was extracted after 2 days of induction with 1 µg/mL doxycycline. Wild-type HCT-8 cells (WT, green), cells transduced with pNG165 without induction (WT OE noDox, gray) and cells transduced with pNG165 and induced with doxycycline (WT OE Dox, orange) are shown. Expression was normalized to U6 levels. Error bars represent the standard error of the mean of three technical replicates. **E -** Percentage of infected cells determined by flow cytometry in wild-type HCT-8 cells (WT, green), cells ectopically expressing the miR-17∼92 cluster without induction (WT OE noDox, gray) and with doxycycline induction (WT OE Dox, orange), infected with Sf2a-GFP for 1 and 4 h. The percentage of GFP-positive cells was determined as in C. Error bars represent the standard deviation of four replicate experiments. Significance was assessed by two-way ANOVA followed by Šidák’s multiple comparison test (***p < 0.001). **F -** Upper panel, representative whole-well images from a plaque assay on CRISPRa-NTC and CRISPRa-MIR17HG cells infected with Sf2a-GFP at MOI 0.001 for 72 h. Images were acquired by fluorescence microscopy and stitched to reconstitute the whole well. Lower panel shows quantification of five biological replicate experiments, each performed in three technical replicates, showing the mean plaque area (mm²). Error bars represent the standard deviation of the five biological replicates. Significance was assessed by two-way ANOVA followed by Šidák’s multiple comparison test (ns, not significant). No Significant difference in area was observed between the two cell lines across biological replicates. **G –** Gating strategy used for flow cytometry analysis of HCT-8 cells invaded by Sf2a-TIMER, shown for CRISPRa-NTC cells infected at MOI 10 for 4 h with or without ciprofloxacin (CIP, 0.5 µg/mL), used as a control for ratio shift through inhibition of bacterial replication. Single cells were gated on FSC/SSC parameters, and green (FITC-A) and red (PE-CF594-A) fluorescent populations gated above non-infected control levels were pooled. The green:red fluorescence intensity ratio (FITC:PE-CF594) was calculated for each cell, and the percentage of infected cells and the geometric mean of the ratios were determined for each sample. **H –** Upper panel, schematic representation of changes in green:red fluorescence ratio reflecting dsRed-TIMER maturation. Fast replicating bacteria accumulate un-matured dsRed-TIMER (higher green:red ratio) while slow replicating bacteria accumulate matured dsRed-TIMER (lower green:red ratio). Lower panel, Validation of green:red ratio changes in CRISPRa-NTC cells infected with Sf2a-TIMER at MOI 10 for 4 and 6 h. Infection was performed as described in the Materials and Methods, and cells were fixed with PFA at the indicated time points before flow cytometry analysis. Ciprofloxacin (0.5 µg/mL), affecting intracellular bacterial replication, was added to the culture medium together with gentamicin and maintained until collection. Bars represent the median green:red ratio of untreated (noCIP) and treated (CIP) populations. **I –** Percentage of infected cells determined by flow cytometry in CRISPRa-NTC (gray) and CRISPRa-MIR17HG (green) cells infected with Sf2a-TIMER for 1, 4 and 6 h. Error bars represent the standard deviation of three replicate experiments. **J –** Green:red ratio in CRISPRa-NTC (gray) and CRISPRa-MIR17HG (green) cells infected with Sf2a-TIMER for 1, 4 and 6 h. The dsRed-TIMER green:red fluorescence intensity ratio (FITC:PE-CF594) was calculated for each cell, and the y-axis shows the geometric mean of the ratios across the population. Error bars represent the standard deviation of three biological replicates. No difference was observed between the two cell lines.

**Figure S13: miRNA and target expression in HCT-8 KO1 and KO2 miR-17∼92 knockout lines. A –** RT-qPCR analysis of miR-17∼92 cluster miRNA levels in WT (gray), KO1 (red) and KO2 (green) HCT-8 cells. miRNA levels were normalized to U6 and are shown relative to HCT-8 WT. Error bars represent the standard deviation of three technical replicates. **B –** RT-qPCR analysis of the expression of known miR-17∼92 targets, BCL2L11 and PTEN (47, 111), and of the predicted target ZNFX1 (TargetScan), in WT (gray), KO1 (red) and KO2 (green) HCT-8 cells, and in HCT-8 cells transfected for 48 h with a mixture of inhibitors targeting all miR-17∼92 cluster miRNAs (anti-miR-MIX, orange) or with non-targeting inhibitors (anti-miR-CTRL, blue) as a negative control. Expression was normalized to RPLP0 levels and is shown relative to HCT-8 WT. Error bars represent the standard deviation of three technical replicates. **C –** RT-qPCR analysis of miR-17∼92 cluster miRNA levels in KO1 and KO2 cells stably transduced with a doxycycline-inducible construct expressing the full cluster (pNG165; Table S15), validating the rescue model. Cells were induced with 1 µg/mL doxycycline for 48 h before RNA extraction. KO1 non-induced (no dox, red) and induced (dox, red with yellow pattern), and KO2 non-induced (no dox, green) and induced (dox, green with yellow pattern) are shown. miRNA levels were normalized to U6 and are shown relative to non-induced condition. Error bars represent the standard deviation of three technical replicates.

**Figure S14: Characterization of the HCT-8 KO1 and KO2 miR-17∼92 knockout lines. A-**Percentage of infected cells (left panel) and corresponding cell counting (right panel) determined by using LUNA cell counting devise, on WT (gray), KO1 (red) and KO2 (green) HCT-8 cells infected (MOI 5) or non-infected (MOI 0) with Sf2a-GFP for 1 and 4 hours. Error bars represent the standard deviation of three replicate experiments. Significance was assessed by two-way ANOVA followed by Šidák’s multiple comparison test (ns, not significant). **B -** Left panel, schematic representation of experimental setup to assess early bacterial association and invasion. Cells were infected, as described in Material and methods, in 6-well plates at MOI 5 and collected 30 min after spinoculation, without gentamicin treatment, so extracellular bacteria are not excluded at this time point. Right panel, percentage of infected HCT-8 WT (gray), KO1 (red) and KO2 (green) cells after a short Sf2a-GFP infection. The percentage of infected cells was determined by flow cytometry using the gating strategy shown in Figure S12C. Error bars represent the standard deviation of two replicate experiments. No difference was observed between the three cell lines. **C –** Immunodetection of spCas9 (approximately 159 kDa) in total protein extracts from HCT116-Cas9 cells transduced with the lentiCas9-Blast lentiviral vector (Addgene #52962). Wild-type HCT-8 cells were used as a negative control. Antibodies are listed in Table S15. **D –** HCT116 cells knockout for MIR17HG were generated by transducing sgRNA targeting MIR17HG promoter using pLentiguide vector (Addgene #52963 ) (KO1 pairs, Table S15) or non-targeting sgRNAs (NTC, Table S15) in to HCT116 stably expressing spCas9. Monoclonal lines were selected by single cell isolation and genotyped by PCR using primer pairs flanking the deletion (Figure 7D, Table S15). **E -** Percentage of infected cells determined by flow cytometry in HCT-116 NTC (gray) and HCT-116 KO1 (red) cells infected with Sf2a-GFP for 1 and 4 hours. Error bars represent the standard deviation of three replicate experiments. Significance was assessed by two-way ANOVA followed by Šidák’s multiple comparison test (*p < 0.05; ns, not significant). **F –** Cell counting determined by using LUNA cell counting devise on HCT-116 NTC (gray) and HCT-116 KO1 (red) cells infected (MOI 5) or non-infected (MOI 0) with Sf2a-GFP for 1 and 4 hours. Error bars represent the standard deviation of three replicate experiments. Significance was assessed by two-way ANOVA followed by Šidák’s multiple comparison test (ns, not significant). **G –** Percentage of infected cells determined by flow cytometry in HCT-8 WT (gray) KO1 (red) and KO2 (green) cells infected with Sf2a-TIMER for 1 and 4 hours. Error bars represent the standard deviation of three replicate experiments. Significance was assessed by two-way ANOVA followed by Šidák’s multiple comparison test (**p < 0.001, ns, not significant).

**Figure S15: Infection of HCT-8 WT, KO1 and KO2 cells following Shigella flexneri 5a WT and the ΔicsA and impact of autophagy inhibition. A –** experimental workflow for HCT-8 WT, KO1 and KO2 infection with Shigella flexneri 5a M90T (Sf5a-GFP) or derived Shigella flexneri 5a ΔIcsA (Sf5a-ΔIcsA-GFP). Cells were infected at MOI 5 by spinoculation as described in the Materials and Methods. Time point t=0 is set after 30 minutes of extracellular bacteria killing with 100 µg/mL gentamicin. **B –** Representative microscopy images of HCT-8 WT and miR-17∼92 knockout (KO1, KO2) cells infected with Shigella flexneri 5a M90T expressing GFP (Sf5a-GFP, green) at MOI 5, 4 h post-infection. Brightfield images show the cells and green fluorescence the bacteria. Scale bar, 100 µm; insets show enlarged regions of interest. **C –** Representative microscopy images of HCT-8 WT and miR-17∼92 knockout (KO1, KO2) cells infected with Shigella flexneri 5a M90T ΔicsA expressing GFP (Sf5a-ΔicsA-GFP, green) at MOI 5, 4 h post-infection. Brightfield images show the cells and green fluorescence the bacteria. Scale bar, 100 µm; insets show enlarged regions of interest. **D –** Cell counting determined by using LUNA cell counting devise on HCT-8 WT (gray), HCT-8 KO1 (red) and HCT-8 KO2 (green) cells infected (MOI 5) or non-infected (MOI 0) with Shigella flexneri 5a M90T expressing GFP (Sf5a-GFP) for 1 and 4 hours. Error bars represent the standard deviation of three replicate experiments. Significance was assessed by two-way ANOVA followed by Šidák’s multiple comparison test (ns, not significant). **E -** Percentage of Sf5a-GFP infected HCT-8 WT (gray), KO1 (red) and KO2 (green) cells at 1 and 4 h post-infection, determined by flow cytometry using the gating strategy shown in Figure S12C. Error bars represent the standard deviation of three replicate experiments. Significance was assessed by repeated-measures two-way ANOVA followed by Šidák’s multiple comparison test (**p < 0.01; ***p < 0.001; ns, not significant). **F –** Percentage of Sf5a-ΔIcsA-GFP infected HCT-8 WT (gray), KO1 (red) and KO2 (green) cells at 1 and 4 h post-infection, determined by flow cytometry using the gating strategy shown in Figure S12C. Error bars represent the standard deviation of three replicate experiments. Significance was assessed by repeated-measures two-way ANOVA followed by Šidák’s multiple comparison test ( **p < 0.01; ***p < 0.001; ns, not significant). **G -** Stacked bar plots showing ULK1 and ATG16L1 gene expression abundance (TPM) calculated from the old (gray) and new (red) RNA fractions (Table S9) for invaded, bystander and non-infected cells. Bars show the mean of three replicates and error bars the standard deviation. **H -** Cell counting determined by using LUNA cell counting devise on HCT-8 WT (gray), KO1 (red) and KO2 (green) cells infected (MOI 5) or non-infected (MOI 0) with Sf2a-GFP for 1 and 4 hours in ULK1 inhibition conditions (related to figure 8D). Error bars represent the standard deviation of three replicate experiments. Significance was assessed by two-way ANOVA followed by Šidák’s multiple comparison test (ns, not significant).

**Figure S16: Infection of HCT-8 WT, KO1 and KO2 cells with Salmonella enterica. A** – Representative microscopy images of HCT-8 WT and miR-17∼92 knockout (KO1, KO2) cells infected with Salmonella enterica serovar Typhimurium expressing GFP (Salmonella-GFP, green) at MOI 10, 4 and 20 h post-infection. Brightfield images show the cells and green fluorescence the bacteria. Scale bar, 100 µm. **B** – Mean GFP fluorescence of all GFP-positive events in *Salmonella*-GFP-infected HCT-8 WT (gray), KO1 (red) and KO2 (green) cells at 4 and 20 h post-infection, measured by flow cytometry using the gating strategy shown in Figure S12C. Error bars represent the standard deviation of three replicate experiments. Significance was assessed by two-way ANOVA followed by Šidák’s multiple comparison test (ns, not significant).

**Figure S17: SINV infection is impaired in HCT-8 cells lacking the miR-17∼92 cluster. A –** Representative images of HCT-8 WT and miR-17∼92 knockout (KO1, KO2) cells infected with GFP-expressing Sindbis virus (SINV-GFP) at MOI 1, 24 h post-infection. Upper panels, merged brightfield and GFP (green) signal; lower panels, GFP signal alone in grayscale. Images were acquired on a CellCyte X system (Discover Echo). Scale bar, 100 µm. **B –** SINV-GFP infection kinetics in HCT-8 WT, KO1 and KO2 cells. The relative GFP fluorescence area (%) was measured every 3 h for 48 h after infection at MOI 0.1 or 1, using the CellCyte X automated live-cell imaging system. Results represent the mean ± standard deviation of four biological replicates.

## REFERENCES

1. Denzer, L., Schroten, H. and Schwerk, C. (2020) From Gene to Protein—How Bacterial Virulence Factors Manipulate Host Gene Expression During Infection. IJMS, 21, 3730.

2. Westermann, A.J. and Vogel, J. (2021) Cross-species RNA-seq for deciphering host–microbe interactions. Nat Rev Genet, 22, 361–378.

3. Carpenter, S., Ricci, E.P., Mercier, B.C., et al. (2014) Post-transcriptional regulation of gene expression in innate immunity. Nat Rev Immunol, 14, 361–376.

4. Schnupf, P. and Sansonetti, P.J. (2019) Shigella Pathogenesis: New Insights through Advanced Methodologies. Microbiol Spectr, 7, 7.2.28.

5. Pakbin, B., Brück, W.M. and Brück, T.B. (2023) Molecular Mechanisms of Shigella Pathogenesis; Recent Advances. IJMS, 24, 2448.

6. Kieser, K.J. and Kagan, J.C. (2017) Multi-receptor detection of individual bacterial products by the innate immune system. Nat Rev Immunol, 17, 376–390.

7. Li, D. and Wu, M. (2021) Pattern recognition receptors in health and diseases. Sig Transduct Target Ther, 6, 291.

8. Girardin, S.E., Boneca, I.G., Carneiro, L.A.M., et al. (2003) Nod1 Detects a Unique Muropeptide from Gram-Negative Bacterial Peptidoglycan. Science, 300, 1584–1587.

9. Girardin, S.E., Tournebize, R., Mavris, M., et al. (2001) CARD4/Nod1 mediates NF-κB and JNK activation by invasive Shigella flexneri. EMBO Rep, 2, 736–742.

10. Shi, J., Zhao, Y., Wang, Y., et al. (2014) Inflammatory caspases are innate immune receptors for intracellular LPS. Nature, 514, 187–192.

11. Sun, S.-C. (2017) The non-canonical NF-κB pathway in immunity and inflammation. Nat Rev Immunol, 17, 545–558.

12. Trindade, B.C. and Chen, G.Y. (2020) NOD1 and NOD2 in inflammatory and infectious diseases. Immunological Reviews, 297, 139–161.

13. Kasper, C.A., Sorg, I., Schmutz, C., et al. (2010) Cell-Cell Propagation of NF-κB Transcription Factor and MAP Kinase Activation Amplifies Innate Immunity against Bacterial Infection. Immunity, 33, 804–816.

14. Lippmann, J., Gwinner, F., Rey, C., et al. (2015) Bacterial Internalization, Localization, and Effectors Shape the Epithelial Immune Response during Shigella flexneri Infection. Infect Immun, 83, 3624–3637.

15. Puhar, A., Tronchère, H., Payrastre, B., et al. (2013) A Shigella Effector Dampens Inflammation by Regulating Epithelial Release of Danger Signal ATP through Production of the Lipid Mediator PtdIns5P. Immunity, 39, 1121–1131.

16. Martín-González, L., Ramos, B., Huang, Y., et al. (2026) Cell-autonomous immunity as an integrated immune network against bacterial and viral pathogens. Nat Microbiol, 11, 2098–2111.

17. Mostowy, S. and Shenoy, A.R. (2015) The cytoskeleton in cell-autonomous immunity: structural determinants of host defence. Nat Rev Immunol, 15, 559–573.

18. Randow, F., MacMicking, J.D. and James, L.C. (2013) Cellular Self-Defense: How Cell-Autonomous Immunity Protects Against Pathogens. Science, 340, 701–706.

19. Mostowy, S., Bonazzi, M., Hamon, M.A., et al. (2010) Entrapment of Intracytosolic Bacteria by Septin Cage-like Structures. Cell Host & Microbe, 8, 433–444.

20. Krokowski, S., Lobato-Márquez, D., Chastanet, A., et al. (2018) Septins Recognize and Entrap Dividing Bacterial Cells for Delivery to Lysosomes. Cell Host & Microbe, 24, 866–874.e4.

21. Ogawa, M., Yoshimori, T., Suzuki, T., et al. (2005) Escape of Intracellular Shigella from Autophagy. Science, 307, 727–731.

22. Krokowski, S. and Mostowy, S. (2016) Interactions between Shigella flexneri and the Autophagy Machinery. Front. Cell. Infect. Microbiol., 6.

23. Wandel, M.P., Pathe, C., Werner, E.I., et al. (2017) GBPs Inhibit Motility of Shigella flexneri but Are Targeted for Degradation by the Bacterial Ubiquitin Ligase IpaH9.8. Cell Host & Microbe, 22, 507–518.e5.

24. Li, P., Jiang, W., Yu, Q., et al. (2017) Ubiquitination and degradation of GBPs by a Shigella effector to suppress host defence. Nature, 551, 378–383.

25. Ashida, H., Suzuki, T. and Sasakawa, C. (2021) Shigella infection and host cell death: a double-edged sword for the host and pathogen survival. Current Opinion in Microbiology, 59, 1–7.

26. Kobayashi, T., Ogawa, M., Sanada, T., et al. (2013) The Shigella OspC3 Effector Inhibits Caspase-4, Antagonizes Inflammatory Cell Death, and Promotes Epithelial Infection. Cell Host & Microbe, 13, 570–583.

27. Killackey, S.A., Sorbara, M.T. and Girardin, S.E. (2016) Cellular Aspects of Shigella Pathogenesis: Focus on the Manipulation of Host Cell Processes. Front. Cell. Infect. Microbiol., 6.

28. Arbibe, L., Kim, D.W., Batsche, E., et al. (2007) An injected bacterial effector targets chromatin access for transcription factor NF-κB to alter transcription of host genes involved in immune responses. Nat Immunol, 8, 47–56.

29. Harouz, H., Rachez, C., Meijer, B.M., et al. (2014) Shigella flexneri targets the HP 1γ subcode through the phosphothreonine lyase O sp F. The EMBO Journal, 33, 2606–2622.

30. Avraham, R., Haseley, N., Brown, D., et al. (2015) Pathogen Cell-to-Cell Variability Drives Heterogeneity in Host Immune Responses. Cell, 162, 1309–1321.

31. Hentze, M.W., Castello, A., Schwarzl, T., et al. (2018) A brave new world of RNA-binding proteins. Nat Rev Mol Cell Biol, 19, 327–341.

32. Tawk, C., Sharan, M., Eulalio, A., et al. (2017) A systematic analysis of the RNA-targeting potential of secreted bacterial effector proteins. Sci Rep, 7, 9328.

33. Pagliuso, A., Tham, T.N., Allemand, E., et al. (2019) An RNA-Binding Protein Secreted by a Bacterial Pathogen Modulates RIG-I Signaling. Cell Host & Microbe, 26, 823–835.e11.

34. McCaffrey, K., Gaussmann, S., Ng, G.Z., et al. (2026) Bacterial effector modifies host messenger RNA to promote virulence. Cell Host & Microbe, 10.1016/j.chom.2026.07.018.

35. Levdansky, Y., Deme, J.C., Turner, D.J., et al. (2025) Intracellular pathogen effector reprograms host gene expression by inhibiting mRNA decay. Nat Commun, 16, 6452.

36. Bartel, D.P. (2018) Metazoan MicroRNAs. Cell, 173, 20–51.

37. Shang, R., Lee, S., Senavirathne, G., et al. (2023) microRNAs in action: biogenesis, function and regulation. Nat Rev Genet, 24, 816–833.

38. Groeger, L., Meese, E. and Keller, A. (2026) The Role of MicroRNAs in Viral and Bacterial Infections. Annual Review of Pathology: Mechanisms of Disease, 21, 373–397.

39. Aguilar, C., Mano, M. and Eulalio, A. (2019) MicroRNAs at the Host–Bacteria Interface: Host Defense or Bacterial Offense. Trends in Microbiology, 27, 206–218.

40. Maudet, C., Mano, M., Sunkavalli, U., et al. (2014) Functional high-throughput screening identifies the miR-15 microRNA family as cellular restriction factors for Salmonella infection. Nat Commun, 5, 4718.

41. Dias, J., Franco, C.H., Alcantara, L.M., et al. (2026) The miR-744-5p/connexin 43 axis modulates Salmonella-containing vacuole association with the Golgi network. EMBO J, 10.1038/s44318-026-00929-3.

42. Sunkavalli, U., Aguilar, C., Silva, R.J., et al. (2017) Analysis of host microRNA function uncovers a role for miR-29b-2-5p in Shigella capture by filopodia. PLoS Pathog, 13, e1006327.

43. Aguilar, C., Cruz, A.R., Rodrigues Lopes, I., et al. (2020) Functional screenings reveal different requirements for host microRNAs in Salmonella and Shigella infection. Nat Microbiol, 5, 192–205.

44. Reisacher, C., Saifi, E., Ageron, E., et al. (2025) The Human-Specific _MIR_ -6762-5p Is an Activator of R_HOA_ GTP_ASE E_nhancing SHIGELLA FLEXNERI Intercellular Spreading. Molecular Microbiology, 123, 420–432.

45. Gebert, L.F.R. and MacRae, I.J. (2019) Regulation of microRNA function in animals. Nat Rev Mol Cell Biol, 20, 21–37.

46. Marzi, M.J., Ghini, F., Cerruti, B., et al. (2016) Degradation dynamics of microRNAs revealed by a novel pulse-chase approach. Genome Res., 26, 554–565.

47. Mogilyansky, E. and Rigoutsos, I. (2013) The miR-17/92 cluster: a comprehensive update on its genomics, genetics, functions and increasingly important and numerous roles in health and disease. Cell Death Differ, 20, 1603–1614.

48. O’Donnell, K.A., Wentzel, E.A., Zeller, K.I., **et al.** (2005) c-Myc-regulated microRNAs modulate E2F1 expression. Nature, 435, 839–843.

49. Woods, K., Thomson, J.M. and Hammond, S.M. (2007) Direct Regulation of an Oncogenic Micro-RNA Cluster by E2F Transcription Factors. Journal of Biological Chemistry, 282, 2130–2134.

50. Zhou, R., Hu, G., Gong, A.-Y., et al. (2010) Binding of NF-kappaB p65 subunit to the promoter elements is involved in LPS-induced transactivation of miRNA genes in human biliary epithelial cells. Nucleic Acids Research, 38, 3222–3232.

51. Strickertsson, J., Rasmussen, L. and Friis-Hansen, L. (2014) Enterococcus faecalis Infection and Reactive Oxygen Species Down-Regulates the miR-17-92 Cluster in Gastric Adenocarcinoma Cell Culture. Genes, 5, 726–738.

52. Queiroz, R.M.L., Smith, T., Villanueva, E., et al. (2019) Comprehensive identification of RNA–protein interactions in any organism using orthogonal organic phase separation (OOPS). Nat Biotechnol, 37, 169–178.

53. Herzog, V.A., Reichholf, B., Neumann, T., et al. (2017) Thiol-linked alkylation of RNA to assess expression dynamics. Nat Methods, 14, 1198–1204.

54. Hu, L. and Wai, T.T. (2017) Comparing invasive effects of five foodborne bacterial pathogens in human embryonic intestine 407 cells and human ileocecum HCT-8 cells. Asian Pacific Journal of Tropical Biomedicine, 7, 937–944.

55. Gerstberger, S., Hafner, M. and Tuschl, T. (2014) A census of human RNA-binding proteins. Nat Rev Genet, 15, 829–845.

56. Herzog, V.A., Fasching, N. and Ameres, S.L. (2020) Determining mRNA Stability by Metabolic RNA Labeling and Chemical Nucleoside Conversion. In LaCava, J., Vaňáčová, Š. (eds), The Eukaryotic RNA Exosome, Methods in Molecular Biology. Springer New York, New York, NY, Vol. 2062, pp. 169–189.

57. Favre, A. (1990) In viva incorporation of the intrinsic photolabel 4-thiouridine into Escherichia coli RNAs. BIOCHEMICAL AND BIOPHYSICAL RESEARCH COMMUNICATIONS, 166.

58. Meng, L., Guo, Y., Tang, Q., et al. (2020) Metabolic RNA labeling for probing RNA dynamics in bacteria. Nucleic Acids Research, 48, 12566–12576.

59. Ashida, H., Mimuro, H. and Sasakawa, C. (2015) Shigella Manipulates Host Immune Responses by Delivering Effector Proteins with Specific Roles. Front. Immunol., 6.

60. Reiterer, V., Grossniklaus, L., Tschon, T., et al. (2011) Shigella flexneri type III secreted effector OspF reveals new crosstalks of proinflammatory signaling pathways during bacterial infection. Cellular Signalling, 23, 1188–1196.

61. Wang, Y., Lu, J., He, L., et al. (2011) Triptolide (TPL) Inhibits Global Transcription by Inducing Proteasome-Dependent Degradation of RNA Polymerase II (Pol II). PLoS ONE, 6, e23993.

62. Sladitschek, H.L. and Neveu, P.A. (2016) Bidirectional Promoter Engineering for Single Cell MicroRNA Sensors in Embryonic Stem Cells. PLoS ONE, 11, e0155177.

63. Claudi, B., Spröte, P., Chirkova, A., et al. (2014) Phenotypic Variation of Salmonella in Host Tissues Delays Eradication by Antimicrobial Chemotherapy. Cell, 158, 722–733.

64. Martin, K.R., Celano, S.L., Solitro, A.R., et al. (2018) A Potent and Selective ULK1 Inhibitor Suppresses Autophagy and Sensitizes Cancer Cells to Nutrient Stress. iScience, 8, 74–84.

65. Aguilar, C., Costa, S., Maudet, C., et al. (2021) Reprogramming of microRNA expression via E2F1 downregulation promotes Salmonella infection both in infected and bystander cells. Nat Commun, 12, 3392.

66. Orvedahl, A., MacPherson, S., Sumpter, R., et al. (2010) Autophagy Protects against Sindbis Virus Infection of the Central Nervous System. Cell Host & Microbe, 7, 115–127.

67. Zhang, Q., Xian, W., Li, Z., et al. (2024) Shigella induces stress granule formation by ADP-riboxanation of the eIF3 complex. Cell Reports, 43, 113789.

68. Vonaesch, P., Campbell-Valois, F.-X., Dufour, A., et al. (2016) Shigella flexneri modulates stress granule composition and inhibits stress granule aggregation: Shigella flexneri affects stress granule formation. Cellular Microbiology, 18, 982–997.

69. Turner, M. and Díaz-Muñoz, M.D. (2018) RNA-binding proteins control gene expression and cell fate in the immune system. Nat Immunol, 19, 120–129.

70. Ngondo, R.P., Cirera-Salinas, D., Yu, J., et al. (2018) Argonaute 2 Is Required for Extra-embryonic Endoderm Differentiation of Mouse Embryonic Stem Cells. Stem Cell Reports, 10, 461–476.

71. Su, H., Meng, S., Lu, Y., et al. (2011) Mammalian hyperplastic discs Homolog EDD Regulates miRNA-Mediated Gene Silencing. Molecular Cell, 43, 97–109.

72. Kamenska, A., Simpson, C., Vindry, C., et al. (2016) The DDX6–4E-T interaction mediates translational repression and P-body assembly. Nucleic Acids Res, 44, 6318–6334.

73. Wu, H., Wang, F., Hu, S., et al. (2012) MiR-20a and miR-106b negatively regulate autophagy induced by leucine deprivation via suppression of ULK1 expression in C2C12 myoblasts. Cellular Signalling, 24, 2179–2186.

74. Liu, L., He, J., Wei, X., et al. (2017) MicroRNA-20a-mediated loss of autophagy contributes to breast tumorigenesis by promoting genomic damage and instability. Oncogene, 36, 5874–5884.

75. Liu, W., Zhou, Y., Peng, T., et al. (2018) Nε-fatty acylation of multiple membrane-associated proteins by Shigella IcsB effector to modulate host function. Nat Microbiol, 3, 996–1009.

76. Dong, N., Zhu, Y., Lu, Q., et al. (2012) Structurally Distinct Bacterial TBC-like GAPs Link Arf GTPase to Rab1 Inactivation to Counteract Host Defenses. Cell, 150, 1029–1041.

77. Xu, Y., Zhou, P., Cheng, S., et al. (2019) A Bacterial Effector Reveals the V-ATPase-ATG16L1 Axis that Initiates Xenophagy. Cell, 178, 552–566.e20.

78. Skerniskyte, J., Mulet, C., André, A.C., et al. (2023) Ascorbate deficiency increases progression of shigellosis in guinea pigs and mice infection models. Gut Microbes, 15, 2271597.

79. Roche, B., Claudi, B., Cunrath, O., et al. (2025) A Salmonella subset exploits erythrophagocytosis to subvert SLC11A1-imposed iron deprivation. Cell Host & Microbe, 33, 632–642.e4.

80. Bernardini, M.L., Mounier, J., d’Hauteville, H., et al. (1989) Identification of icsA, a plasmid locus of Shigella flexneri that governs bacterial intra- and intercellular spread through interaction with F-actin. Proc. Natl. Acad. Sci. U.S.A., 86, 3867–3871.

81. Villanueva, E., Smith, T., Queiroz, R.M.L., et al. (2020) Efficient recovery of the RNA-bound proteome and protein-bound transcriptome using phase separation (OOPS). Nat Protoc, 15, 2568–2588.

82. Korotkevich, G., Sukhov, V., Budin, N., et al. (2016) Fast gene set enrichment analysis. 10.1101/060012.

83. Channathodiyil, P. and Houseley, J. (2021) Glyoxal fixation facilitates transcriptome analysis after antigen staining and cell sorting by flow cytometry. PLoS ONE, 16, e0240769.

84. Duffy, E.E., Schofield, J.A. and Simon, M.D. (2019) Gaining insight into transcriptome-wide RNA population dynamics through the chemistry of 4-thiouridine. WIREs RNA, 10, e1513.

85. Matsushima, W., Herzog, V.A., Neumann, T., et al. (2019) Sequencing cell-type-specific transcriptomes with SLAM-ITseq. Nat Protoc, 14, 2261–2278.

86. Wang, L., Wang, S. and Li, W. (2012) RSeQC: quality control of RNA-seq experiments. Bioinformatics, 28, 2184–2185.

87. Li, H., Handsaker, B., Wysoker, A., et al. (2009) The Sequence Alignment/Map format and SAMtools. Bioinformatics, 25, 2078–2079.

88. Ramírez, F., Ryan, D.P., Grüning, B., et al. (2016) deepTools2: a next generation web server for deep-sequencing data analysis. Nucleic Acids Res, 44, W160–W165.

89. Jürges, C., Dölken, L. and Erhard, F. (2018) Dissecting newly transcribed and old RNA using GRAND-SLAM. Bioinformatics, 34, i218–i226.

90. Rummel, T., Sakellaridi, L. and Erhard, F. (2023) grandR: a comprehensive package for nucleotide conversion RNA-seq data analysis. Nat Commun, 14, 3559.

91. Love, M.I., Huber, W. and Anders, S. (2014) Moderated estimation of fold change and dispersion for RNA-seq data with DESeq2. Genome Biol, 15, 550.

92. Wu, T., Hu, E., Xu, S., et al. (2021) clusterProfiler 4.0: A universal enrichment tool for interpreting omics data. The Innovation, 2, 100141.

93. Liberzon, A., Birger, C., Thorvaldsdóttir, H., et al. (2015) The Molecular Signatures Database Hallmark Gene Set Collection. Cell Systems, 1, 417–425.

94. Elizarraras, J.M., Liao, Y., Shi, Z., et al. (2024) WebGestalt 2024: faster gene set analysis and new support for metabolomics and multi-omics. Nucleic Acids Research, 52, W415–W421.

95. Licursi, V., Conte, F., Fiscon, G., et al. (2019) MIENTURNET: an interactive web tool for microRNA-target enrichment and network-based analysis. BMC Bioinformatics, 20, 545.

96. Cui, S., Yu, S., Huang, H.-Y., et al. (2025) miRTarBase 2025: updates to the collection of experimentally validated microRNA–target interactions. Nucleic Acids Research, 53, D147–D156.

97. Agarwal, V., Bell, G.W., Nam, J.-W., et al. (2015) Predicting effective microRNA target sites in mammalian mRNAs. eLife, 4, e05005.

98. Friedländer, M.R., Mackowiak, S.D., Li, N., et al. (2012) miRDeep2 accurately identifies known and hundreds of novel microRNA genes in seven animal clades. Nucleic Acids Research, 40, 37–52.

99. Kozomara, A., Birgaoanu, M. and Griffiths-Jones, S. (2019) miRBase: from microRNA sequences to function. Nucleic Acids Research, 47, D155–D162.

100. Langmead, B., Trapnell, C., Pop, M., et al. (2009) Ultrafast and memory-efficient alignment of short DNA sequences to the human genome. Genome Biol, 10, R25.

101. Schindelin, J., Arganda-Carreras, I., Frise, E., et al. (2012) Fiji: an open-source platform for biological-image analysis. Nat Methods, 9, 676–682.

102. Stirling, D.R., Swain-Bowden, M.J., Lucas, A.M., et al. (2021) CellProfiler 4: improvements in speed, utility and usability. BMC Bioinformatics, 22, 433.

103. Li, X., Zhao, X., Fang, Y., et al. (1998) Generation of Destabilized Green Fluorescent Protein as a Transcription Reporter. Journal of Biological Chemistry, 273, 34970–34975.

104. Konermann, S., Brigham, M.D., Trevino, A.E., et al. (2015) Genome-scale transcriptional activation by an engineered CRISPR-Cas9 complex. Nature, 517, 583–588.

105. Sanson, K.R., Hanna, R.E., Hegde, M., et al. (2018) Optimized libraries for CRISPR-Cas9 genetic screens with multiple modalities. Nat Commun, 9, 5416.

106. Wettstein, R., Bodak, M. and Ciaudo, C. (2015) Generation of a Knockout Mouse Embryonic Stem Cell Line Using a Paired CRISPR/Cas9 Genome Engineering Tool. In Turksen, K. (ed), Embryonic Stem Cell Protocols, Methods in Molecular Biology. Springer New York, New York, NY, Vol. 1341, pp. 321–343.

107. Poore, K., Lenneman, B.R. and Faherty, C.S. (2024) Epithelial Cell Infection Analyses with Shigella. JoVE, 10.3791/66426.

108. Sharma, A. and Puhar, A. (2019) Gentamicin Protection Assay to Determine the Number of Intracellular Bacteria during Infection of Human TC7 Intestinal Epithelial Cells by Shigella flexneri. BIO-PROTOCOL, 9.

109. Girardi, E., Messmer, M., Lopez, P., et al. (2022) Proteomics-based determination of double stranded RNA interactome reveals known and new factors involved in Sindbis virus infection. RNA, 10.1261/rna.079270.122.

110. Perez-Riverol, Y., Bandla, C., Kundu, D.J., et al. (2025) The PRIDE database at 20 years: 2025 update. Nucleic Acids Research, 53, D543–D553.

111. Ventura, A., Young, A.G., Winslow, M.M., et al. (2008) Targeted Deletion Reveals Essential and Overlapping Functions of the miR-17∼ 92 Family of miRNA Clusters. Cell, 132, 875–886.

