## Supplementary material for "Invaded epithelial cells restrain miR-17∼92 activity to limit Shigella flexneri infection": Table S15

**Table S15 :** Antibodes, constructions, primers and oligos used in this study

### ANTIBODIES

| | |
|---|---|
| anti-Cas9 | NOVUS BIOLOGICALS (NBP2-36440) |
| anti-ACTIN | PROTEINTECH (HRP-60008) |
| Anti-dCas9 | NOVUS BIOLOGICALS (NBP2-36440) |
| Anti-Mouse-HRP | PROTEINTECH (SA00001-1) |
| Anti-PTBP1 | PROTEINTECH (12582-1-AP) |
| Anti-FUS | PROTEINTECH (68262-1-Ig) |
| Anti-TUB | PROTEINTECH (66031-1-Ig) |
| Anti-ACT | PROTEINTECH (6609-1-Ig) |
| Anti-H3 | PROTEINTECH (68345-1-Ig) |
| Anti-RecA | Abcam (ab63797) |
| Anti-Rabbit-HRP | PROTEINTECH (SA00001-2) |

### PLASMIDS AND CONSTRUCTS

| | |
|---|---|
| pVSV-G | Addgene #138479 - Lentiviral packaging |
| psPAX2 | Addgene #12260 - Lentiviral packaging |
| pNG161 | Derived from template miReporter-PGK Addgene #82477.<br>PEST destabilising sequence inserted by Gibson assembly in C-TER of both Citrine and mCherry.<br>PEST :<br>AGCCACGGTTTCCCTCCAGAAGTTGAGGAACAAGACGACGGAACGCTCCCGATGAGTTGCGCCCAAGAAAGCGGTATGGATCGCCATCCGGCTGCGTGTGCTTCCGCTCGGATAAACGTCTAG<br>Indibidual microRNA binding sites were cloned in BamHI/NheI site in Citrine 3'UTR, using annealed oligos |
| lenti dCAS9-VP64 | Addgene #61425 - Lentiviral expression of dCas9-VP64 expression (CRISPRa). Blasticidin resistance. |
| pXPR_502 | Addgene #96923 - Lentiviral expression of gRNA scaffold using activator P65 HSF (CRISPRa). Puromycin resistance. |
| pBR08_dsRedTimer | Bacterial expression plasmid for dsRedTIMER, assembled using Gibson assembly.<br>Insert obtained by PCR : DsRedTIMER template pBR118_pSC191_PreyB_2-3-BFPova (Claudi et al., 2014) (PCR primers : ACATGCATTGCAGGCATGCA / TATGTATATCTCCTTCTTAAATCT)<br>Vector obtained by PCR : pBR08 (Roche et al 2025) (RpsM promoter Sonnei and Kanamycin resistance) (Kind gift from Béatrice Roche). PCR primers AAGGAGATATACATAATGGCATCCACCGAGGACG / GCCTGCAATGCATGTCTACAGGAACAGGTGGTAGCGG |
| pBR08_BFP | Bacterial expression plasmid for Blue fluorescence protein (BFP). pBR08 plasmid (RpsM promoter Sonnei and Kanamycin resistance) (Kind gift from béatrice Roche) |
| pBR08_GFPmut3 | Bacterial expression plasmid for Green fluorescne proteins (GFPmut3) from pBR08 plasmid (RpsM promoter Sonnei and Kanamycin resistance) (Kind gift from béatrice Roche) |
| lentiGuide-Puro | Addgene #52963 - lentiviral vector for sgRNA expression (spCas9). Puromycin resistance.<br>sgRNA cloned in BSMBI site using annealled oligos |
| pNG165 | pCW57.1 (Addgene #41393). Lentiviral vector for mir17-92 cluster expression - Doxyxycline inducible promoter and puromycin resistance. Assembled using Gibson assembly. Insert obtained by PCR on genomic DNA (primers bellow) and vector digested NheI/AgeI |
| pXPR_502 lentiviral vector | Addgene #96923. Lentiviral vector for sgRNA expression for CRISPRa SAM system. Puromycin resistance. |
| | sgRNA cloned in BSMBI sites using annealled oligos |
| Px459_V2 | Addgene #62988. Plasmid for transient Cas9 and sgRNA expression. Puromycin resistance.<br>sgRNA cloned in BBSI sites using annealled oligos |

### Oligos annealed and cloned in pNG161 - miRNA binding sites

| | | |
|---|---|---|
| RPN557 | gatccCAAAGTGCTTACAGTGCAGGTAGaagcttg | oligos for miRNA binding site cloning in pNG161 digested with NheI and BamHI - Reverse - sequence hsa-miR-17-5p |
| RPN558 | ctagcaagcttCTACCTGCACTGTAAGCACTTTGg | oligos for miRNA binding site cloning in pNG161 digested with NheI and BamHI - Forward - sequence hsa-miR-17-5p |
| RPN559 | gatccTAAGGTGCATCTAGTGCAGATAGaagcttg | oligos for miRNA binding site cloning in pNG161 digested with NheI and BamHI - Reverse - sequence hsa-miR-18a-5p |
| RPN560 | ctagcaagcttCTATCTGCACTAGATGCACCTTAg | oligos for miRNA binding site cloning in pNG161 digested with NheI and BamHI - Forward - Forward hsa-miR-18a-5p |
| RPN561 | gatccTGTGCAAATCTATGCAAAACTGAaagcttg | oligos for miRNA binding site cloning in pNG161 digested with NheI and BamHI - Reverse - sequence hsa-miR-19a-3p |
| RPN562 | ctagcaagcttTCAGTTTTGCATAGATTTGCACAg | oligos for miRNA binding site cloning in pNG161 digested with NheI and BamHI - Forward - Forward hsa-miR-19a-3p |
| RPN563 | gatccTAAAGTGCTTATAGTGCAGGTAGaagcttg | oligos for miRNA binding site cloning in pNG161 digested with NheI and BamHI - Reverse - sequence hsa-miR-20a-5p |
| RPN564 | ctagcaagcttCTACCTGCACTATAAGCACTTTAg | oligos for miRNA binding site cloning in pNG161 digested with NheI and BamHI - Forward - Forward hsa-miR-20a-5p |
| RPN565 | gatccTGTGCAAATCCATGCAAAACTGAaagcttg | oligos for miRNA binding site cloning in pNG161 digested with NheI and BamHI - Reverse - sequence hsa-miR-19b-3p |
| RPN566 | ctagcaagcttTCAGTTTTGCATGGATTTGCACAg | oligos for miRNA binding site cloning in pNG161 digested with NheI and BamHI - Forward - Forward hsa-miR-19b-3p |
| RPN567 | gatccTATTGCACTTGTCCCGGCCTGTaagcttg | oligos for miRNA binding site cloning in pNG161 digested with NheI and BamHI - Reverse - sequence hsa-miR-92a-3p |
| RPN568 | ctagcaagcttACAGGCCGGGACAAGTGCAATAg | oligos for miRNA binding site cloning in pNG161 digested with NheI and BamHI - Forward - Forward hsa-miR-92a-3p |

### Oligos annealed and cloned in pLentiguide-puro, PX459_V2 or pXPR_502 - sgRNAs

| | | |
|---|---|---|
| RPN452 | caccgCCGCCAAGAACGAGCCGCCG | oligo for sgRNA cloning in PX459v2 or pLentiguide FW_sgRNA1_MIR17HG KO1 sgRNA1 |
| RPN453 | aaacCGGCGGCTCGTTCTTGGCGGc | oligo for sgRNA cloning in PX459v2 or pLentiguide REV_sgRNA1_MIR17HG KO1 sgRNA1 |
| RPN454 | caccgGATGCGGCTGCCACACGCCG | oligo for sgRNA cloning in PX459v2 or pLentiguide FW_sgRNA2_MIR17HG KO1 sgRNA2 |
| RPN455 | aaacCGGCGTGTGGCAGCCGCATCc | oligo for sgRNA cloning in PX459v2 or pLentiguide REV_sgRNA2_MIR17HG KO1 sgRNA2 |
| RPN456 | caccgATTCAGCATAATCCCTAATG | oligo for sgRNA cloning in PX459v2 or pLentiguide FW_sgRNA3_MIR17HG KO2 sgRNA1 |
| RPN457 | aaacCATTAGGGATTATGCTGAATc | oligo for sgRNA cloning in PX459v2 or pLentiguide REV_sgRNA3_MIR17HG KO2 sgRNA1 |
| RPN458 | caccgAATGCCAAGAGTGCAGCGGT | oligo for sgRNA cloning in PX459v2 or pLentiguide FW_sgRNA4_MIR17HG KO2 sgRNA2 |
| RPN459 | aaacACCGCTGCACTCTTGGCATTc | oligo for sgRNA cloning in PX459v2 or pLentiguide REV_sgRNA4_MIR17HG KO2 sgRNA2 |
| RPN164 | caccgCAACGTCGCGAACGTCGTAT | oligo for sgRNA cloning pLentiguide or pXPR_502 vectors for CRISPR KO or activation. FW_Non-targeting control #1 |
| RPN165 | aaacATACGACGTTCGCGACGTTGc | oligo for sgRNA cloning pLentiguide or pXPR_502 vectors for CRISPR KO or activation. REV_Non-targeting control #1 |
| RPN699 | caccgAAAATTATCGGAAACGGTAG | oligo for sgRNA cloning pLentiguide or pXPR_502 vectors for CRISPR KO or activation. FW_Non-targeting control #2 |
| RPN700 | aaacCTACCGTTTCCGATAATTTTc | oligo for sgRNA cloning pLentiguide or pXPR_502 vectors for CRISPR KO or activation. REV_Non-targeting control #2 |
| RPN158 | caccgCGCCAAGAACGAGCCGCCGT | oligo for sgRNA cloning in pXPR_502 for CRISPR activation. FW_MIR17HG promoter #1 |
| RPN159 | aaacACGGCGGCTCGTTCTTGGCGc | oligo for sgRNA cloning in pXPR_502 for CRISPR activation. REV_MIR17HG promoter #1 |
| RPN416 | caccgTTTATGCTAATGAGGGAGTG | oligo for sgRNA cloning in pXPR_502 for CRISPR activation. FW_MIR17HG promoter #2 |
| RPN417 | aaacCACTCCCTCATTAGCATAAAc | oligo for sgRNA cloning in pXPR_502 for CRISPR activation. REV_MIR17HG promoter #2 |

### PCR primers

| | | |
|---|---|---|
| RPN460 | GGCCCCTAATTACCTCGGAA | Genotyping PCR - KO1 MIR17HG Forward |
| RPN461 | AGGCGCTTTAACTCTCGCC | Genotyping PCR - KO1 MIR17HG Reverse |
| RPN462 | GAAGAGCCACCACTTCCAGT | Genotyping PCR - KO2 MIR17HG Forward |
| RPN463 | AGAAGGCAGAAATGCTGGGT | Genotyping PCR - KO2 MIR17HG Reverse |
| RPN713 | cagatcgcctggagaattggTTGAGGTGTTAATTCTAATTATCTATTTC | Primer to amplify from Genomic DNA miR17-92 cluster for gibson assembly cloning into pCW57.1 digested NheI/AgeI |
| RPN714 | gtggtggtggtggtggtggaTTCATGTATCTTGTACATTTAACAG | Primer to amplify from Genomic DNA miR17-92 cluster for gibson assembly cloning into pCW57.1 digested NheI/AgeI |

### Sequencing Oligos

| | | |
|---|---|---|
| RPN838 | GATCACATGGTCCTGCTG | Verify presence of miRNA binding site in pNG161 by sanger sequencing. Used with reverse miRNA oligo for genotyping PCR. |
| RPN59 | gagggcctatttcccatgatt | Verify presence of sgRNA in pX459/pLentiguide/pXR_502 by sanger sequencing. Used with reverse miRNA oligo for genotyping PCR. |

### RT-qPCR primers

| | | |
|---|---|---|
| RPN385 | AGCAAATGCTGAGAAGACTTCTGG | ATP5F1 FW |
| RPN386 | TGCCCACACATCTTCACCTTGG | ATP5F1 REV |
| RPN824 | CAAGAGTTGCGGCGTATTGGAG | BCL2L11 FW |
| RPN825 | ACACCAGGCGGACAATGTAACG | BCL2L11 REV |
| RPN715 | AGGTGGACCTGGAGACTCTCAG | CDKN1A FW |
| RPN716 | TCCTCTTGGAGAAGATCAGCCG | CDKN1A REV |
| RPN816 | ACCGAGCACATTCCAACTACCG | CEMIP FW |
| RPN817 | GGCAGAGATGATTGAGAGGAACG | CEMIP REV |
| RPN173 | CGTCCTCGGATTCTCTGCTC | MYC FW |
| RPN174 | GCTGCGTAGTTGTGCTGATG | MYC REV |
| RPN719 | CCTAATGCCCTGATGACTCCAC | NFAT5 FW |
| RPN720 | GTTTGCTGAGTTGATCCAACAGAC | NFAT5 REV |
| RPN638 | CCAAGTCCAGAGCCATTTC | PTEN FW |

| | | |
|---|---|---|
| RPN639 | GTGGGTCCTGAATTGGAGG | PTEN REV |
| RPN387 | TGGTCATCCAGCAGGTGTTCGA | RPLP0 FW |
| RPN388 | ACAGACACTGGCAACATTGCGG | RPLP0 REV |
| RPN281 | CAATGCCCTCATTAAAGCAGCCG | RPLP1 FW |
| RPN282 | CCCTACATTGCAGATGAGGCTC | RPLP1 REV |
| RPN606 | AACGTCAATGAGCAAAGGTATTAA | rrsA FW |
| RPN607 | TACGGGAGGCAGCAGTGG | rrsA REV |
| RPN185 | CTTGGTCCAGAGATCTTCAGCC | RSRC1 FW |
| RPN186 | CGACTTCGTTTCCTTCTGGAGC | RSRC1 REV |
| RPN183 | CACAGAGGATACAGAGGCAAAG | SARNP FW |
| RPN184 | TGTGACCAAGAAGAAGGAGAGA | SARNP REV |
| RPN189 | AAAGTGGAGCAGAACAGTCGGC | WASL FW |
| RPN190 | GTTGGTGGTGTAGACTCTTGGC | WASL REV |
| RPN814 | CCGAGCCAAGAAGGGAATGT | ZNFX1 FW |
| RPN815 | TGTGGGTTTCAGGGTGGTTC | ZNFX1 REV |
| RPN511 | GACTCCTGACAAAATGCAGCC | MIR17HG FW |
| RPN512 | TTACTGCTCAGTTGAGAGGC | MIR17HG REV |
| RPN778 | TGTGACAGCTTCTGTAGCACT | MIR17HG FW |
| RPN779 | AGGACAGTTTGATTGGGCGA | MIR17HG REV |
| RPN820 | GAGACAGTTGTTACCAGTGAGCC | SPRED1 FW |
| RPN821 | TGTCCAAGCCTGGCTGACCAAA | SPRED1 REV |
| RPN735 | TCACCTACCAGGTGTCGGAGTC | SRF FW |
| RPN736 | GTGCTGTTTGGATGGTGGAGGT | SRF REV |

**RT-qPCR primer for miRNA : Mir-X miRNA First-Strand Synthesis Kit (Takara Bio)**

| | | |
|---|---|---|
| RPN513 | CAAAGTGCTTACAGTGCAGGTAG | miR-17 |
| RPN515 | TAAGGTGCATCTAGTGCAGATAG | miR-18a |
| RPN516 | TGTGCAAATCTATGCAAAACTGA | miR-19a |
| RPN517 | TGTGCAAATCCATGCAAAACTGA | miR-19b-1 |
| RPN514 | TAAAGTGCTTATAGTGCAGGTAG | miR-20a |
| RPN527 | CATTGCACTTGTCTCGGTCTGA | miR-25 |
| RPN528 | TCAAGAGCAATAACGAAAAATGT | miR-335 |
| RPN518 | TATTGCACTTGTCCCGGCCTGT | miR-92a-1 |

**miRNA inhibitors (IDT)**

| | | |
|---|---|---|
| anti-miR-17-5p | mC/ZEN/mUmAmCmCmUmGmCmAmCmUmGmUmAmAmGmCmAmCmUmUmU/3ZEN/ | targeting hsa-miR-17-5p |
| anti-miR-18a-5p | mC/ZEN/mUmAmUmCmUmGmCmAmCmUmAmGmAmUmGmCmAmCmCmUmU/3ZEN/ | targeting hsa-miR-18a-5p |
| anti-miR-19a-3p | mU/ZEN/mCmAmGmUmUmUmUmGmCmAmUmAmGmAmUmUmUmGmCmAmC/3ZEN/ | targeting hsa-miR-19a-3p |
| anti-miR-19b-1-3p | mU/ZEN/mCmAmGmUmUmUmUmGmCmAmUmGmGmAmUmUmUmGmCmAmC/3ZEN/ | targeting hsa-miR-19b-1-3p |
| anti-miR-20a-5p | mC/ZEN/mUmAmCmCmUmGmCmAmCmUmAmUmAmAmGmCmAmCmUmUmU/3ZEN/ | targeting hsa-miR-20a-5p |
| anti-miR-92a-1-3p | mA/ZEN/mCmAmGmGmCmCmGmGmGmAmCmAmAmGmUmGmCmAmAmU/3ZEN/ | targeting hsa-miR-92a-1-3p |
| anti-miR-negControl | mG/ZEN/mCmGmUmAmUmUmAmUmAmGmCmCmGmAmUmUmAmAmCmG/3ZEN/ | targeting hsa-miR-negControl |

**NorthernBlot miRNA probes**

| | | |
|---|---|---|
| RPN480 | CTACCTGCACTGTAAGCACTTTG | Northern Blot miRNA hsa-mir-17 5P |
| RPN481 | CTACCTGCACTATAAGCACTTTA | Northern Blot miRNA hsa-mir-20a 5P |
| RPN486 | CTATCTGCACTAGATGCACCTTA | Northern Blot miRNA hsa-mir-18a 5P |
| RPN488 | TCAGTTTTGCATAGATTTGCACA | Northern Blot miRNA hsa-mir-19a 3P |
| RPN489 | TCAGTTTTGCATGGATTTGCACA | Northern Blot miRNA hsa-mir-19b-1 3P and hsa-mir-19b-2 3P |
| RPN491 | ACAGGCCGGGACAAGTGCAATA | Northern Blot miRNA hsa-mir-92a-1 3P and hsa-mir-92a-2 3P |
| RPN492 | GCAGGGGCCATGCTAATCTTCTCTGTATCG | Northern Blot U6 |
